# An AOP-Enriched Knowledge Graph Predicts Novel Human Phthalate-Disease Associations and Explains Their Molecular Mechanisms

**DOI:** 10.64898/2026.12.03.771099

**Authors:** Giorgia Ciancaleoni, Michele Fratello, Lorenzo Campini, Marcella Torres Maia, Alexandra Schaffert, Angela Serra, Dario Greco

## Abstract

Phthalates are ubiquitous environmental chemicals widely used in consumer products, food packaging, and medical devices, and have been associated with a broad range of adverse health outcomes. However, many phthalate-disease associations remain incompletely characterized, and the information needed to reconstruct the mechanistic routes linking exposure to disease is often fragmented across heterogeneous biological and toxicological resources. Here, we performed an integrated analysis of phthalate-induced molecular perturbations and human disease associations using an AOP-enriched knowledge graph. We built the knowledge graph integrating phthalates, genes, diseases, protein-protein interactions, and AOP-relevant events. By combining graph embedding, key event enrichment, and constrained metapath analysis, we identified novel phthalate-disease associations and reconstructed biologically plausible molecular pathways linking phthalate exposure to human diseases. Together, these analyses supported mechanistic interpretation of the resulting hypotheses. More broadly, this strategy enables mechanistically grounded hypothesis generation for chemical safety assessment and may be readily extended to other chemical classes.

## Introduction

Phthalates (phthalic acid esters, PAEs) are synthetic chemicals widely used as plasticizers and additives in consumer products, food packaging materials, personal-care products, toys, and medical devices, resulting in pervasive human exposure through ingestion, inhalation, and dermal absorption (Wang et al. 2019; Giuliani et al. 2020). Epidemiological and experimental studies have linked phthalate exposure with a broad spectrum of adverse outcomes, including endocrine, metabolic, reproductive, respiratory, neurodevelopmental, and immune-related effects (Holland 2018; Hlisníková et al. 2020, 2021; Akanbi et al. 2025). Yet, many phthalate-disease associations remain incompletely characterized because the molecular information required to reconstruct these mechanistic routes is scattered across toxicological, genomic, and disease-related resources, making it difficult to assemble a coherent mechanistic picture.

Knowledge graphs (KGs) offer a principled approach for this integration, representing entities and their relationships as a unified, computable network whose topology captures relational information that cannot be provided by any individual data source alone (Barabási et al. 2011; Serra et al. 2025a). However, KG-derived predictions alone provide limited insight into the biological mechanisms underlying the inferred associations. Adverse outcome pathways (AOPs) offer a structured representation of toxicological causality, formalizing progression from a molecular initiating event (MIE), through key events (KEs) and key event relationships (KERs), to adverse outcomes (AOs) across levels of biological organization (Ankley et al. 2009).

Combining these complementary approaches may therefore support the generation of mechanistically grounded hypotheses regarding chemical-disease relationships. Recent studies have begun integrating AOP information within toxicological KGs to support mechanistic exploration and hypothesis generation (Romano et al. 2022, 2024; Zhu et al. 2025), although approaches that simultaneously predict chemical-disease associations and reconstruct biologically interpretable pathways remain limited.

To address this gap, we integrated phthalate-induced molecular perturbations and disease-associated genes within an AOP-enriched toxicological KG. We hypothesized that (i) integrating heterogeneous molecular and toxicological information within the KG would support the identification of chemical-disease associations; (ii) z-score-based re-ranking would prioritize phthalate-specific disease associations over broadly predicted chemical-disease associations; and (iii) incorporating AOP information would provide mechanistic context for the prioritized associations. The framework integrated chemical-gene interactions, disease-associated molecular information, protein-protein interactions (PPIs), and AOP-relevant events. These hypotheses were investigated through graph-based link prediction, statistical prioritization of phthalate-specific associations, and KE enrichment combined with constrained metapath analysis, respectively. This framework allowed us to reconstruct biologically plausible pathways linking phthalate exposure to disease outcomes, thereby providing mechanistic support for the resulting hypotheses.

## Methods

### Knowledge graph construction

The KG was constructed by integrating chemical-gene and chemical-disease associations from the Comparative Toxicogenomics Database (CTD, downloaded in 2024) (Davis et al. 2025), human PPIs and established KE-KE relationships from AOP-Wiki, represented in the Unified Knowledge Space (UKS) (Pavel et al. 2021), together with KE-gene associations from human-relevant AOPs annotated with human genes (Saarimäki et al. 2023) and disease-gene associations obtained from multiple resources, including CTD and GWAS- and Enrichr-derived disease-gene associations integrated within UKS. Chemical entities were collected from the CTD chemical-gene and chemical-disease datasets. Chemicals were mapped to PubChem IDs (prioritizing CIDs over SIDs) using the PubChem API, with fallback to the chemical name or its synonyms, and compounds without valid mappings were excluded. For chemical-gene associations, only interactions reporting directional effects on gene expression or methylation (increase/decrease) were retained, whereas non-directional interactions and records reporting more than one interaction action were excluded. All relationships were represented as subject-predicate-object (SPO) triples. Gene Symbols were mapped to Ensembl IDs using biomaRt, and unmapped entries were removed. Chemical-disease associations were obtained from CTD, retaining only marker/mechanism relationships and excluding therapeutic and inferred associations. Disease entities from CTD and the disease-gene association resources integrated within UKS were represented using MeSH IDs provided in the respective source datasets. Diseases were additionally mapped to ICD-11 chapters using the WHO ICD-11 API (release 2023-01, MMS linearization). For each disease term, a query was submitted to the API, which performs lexical matching and returns candidate ICD-11 entities ranked by relevance score. The highest-scoring candidate returned by the API was selected for chapter assignment (Supplementary File 2). Of the 5,480 MeSH disease terms, 5,411 were mapped to ICD-11 chapters using the WHO ICD-11 API. The remaining 69 terms, for which no ICD-11 candidate match was retrieved, were manually reviewed and assigned to the most appropriate ICD-11 chapter based on available disease annotations (Supplementary File 3). Exact duplicate SPO triples were removed. The final KG consisted of four node types (chemical, gene, disease, and KE) connected through thirteen distinct edge types. Node and edge types, with their corresponding counts, are reported in Supplementary Table 1.

### Structural categorization of phthalates and related compounds

Compounds assigned to the CTD “Phthalic Acids” category and its descendant terms were grouped into five classes: (i) low-molecular-weight phthalates (LMW) and (ii) high-molecular-weight phthalates (HMW), defined according to alkyl-chain length (C1-C4 and ≥ C5, respectively) (National Research Council 2008), together with (iii) phthalimide derivatives, (iv) other phthalate-related compounds that did not meet the above criteria, and (v) compounds lacking SMILES information. These categories were retained to facilitate comparison of mechanistic patterns across structurally related compounds and compounds sharing common application and exposure contexts, as reported in the literature (Giuliani et al. 2020; European Food Safety Authority (EFSA) et al. 2021; Kazemi et al. 2022; Fernandes et al. 2023).

### Knowledge graph embedding and link prediction

Link prediction was performed on chemical-disease associations, which were selected as the target relation for knowledge graph completion. Chemical-disease edges were randomly split into training (80%), validation (10%), and test (10%) sets (Supplementary Table 2), ensuring that all entities present in the validation and test sets were also represented in the training set. Knowledge graph embeddings (KGE) were learned using the TransE algorithm (Bordes et al. 2013) implemented in LibKGE (Broscheit et al. 2020). Entities and relations were represented as 256-dimensional lookup embeddings. Hyperparameters were optimized through grid search using ranges comparable to those reported for the Drug Repurposing Knowledge Graph (DRKG) (Ratajczak et al. 2022). Model selection was based on validation mean reciprocal rank (MRR), and early stopping was applied with a patience of three evaluations.

Link prediction was subsequently performed in the learned embedding space using the TransE scoring function (*h* + *r* ≈ *t*). For each embedded chemical *c* and relation *r*, a predicted disease embedding 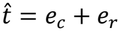 was computed. Disease candidates *d* ∈ *D* were ranked according to their Euclidean distance from 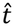, i.e., 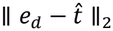, with lower values indicating higher plausibility. Rankings were generated for all chemicals in the KG over the complete disease set. For evaluation, candidate rankings were filtered according to the data split under consideration: no filtering was applied to the training set, training triples were excluded during validation, and both training and validation triples were excluded during test evaluation. Model performance was evaluated on the training, validation, and test sets using MRR and Hits@*K* (*K* = 5, 10, 25, 50, and 100), with performance additionally stratified by ICD-11 chapter (Supplementary Tables 3-6).

### Statistical prioritization of phthalate-disease associations

To assess whether predicted phthalate-disease associations exhibited stronger disease-level signals than expected by chance, predicted TransE distances were arranged into a chemical × disease matrix and restricted to novel chemical-disease pairs absent from the training set. Associations present in the validation and test sets were retained, as these represented links not observed during model training. For each phthalate *i* and disease *j*, we computed a z-score to re-rank predicted associations according to their specificity to phthalates, quantifying how the observed distance deviated from the background distribution of non-phthalate chemicals for that disease: 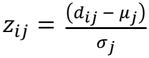 where *d_ij_* is the phthalate-disease distance, *μ_j_* is the mean distance of all non-phthalate chemicals to disease *j*, and *σ_j_* is the corresponding standard deviation (set to 1 when *σ_j_* = 0). Associations with z-scores below −1.65 were retained (Supplementary Fig. 1), and for each phthalate, only the lowest 5% of these z-scores were retained as candidate phthalate-specific associations. For each disease, we then counted the number of phthalates meeting this criterion. Statistical significance was subsequently assessed using a permutation test (1,000 iterations). In each iteration, a random set of 53 non-phthalate chemicals was sampled and removed from the background. Z-scores and per-disease counts were then recomputed against the remaining background, following the same procedure. For each disease, the empirical *p*-value was computed as 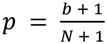 (Phipson and Smyth 2010), 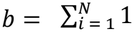 (*T*_i_ ≥ *Tobs)* where T_obs_ is the observed number of phthalate-specific significant predicted associations, T_i_ is the corresponding count obtained in the *i*-th permutation, and *N* = 1,000. This test evaluated whether the phthalate set showed stronger disease-level associations than expected from random non-phthalate chemical subsets of equal size. The same procedure was applied at the ICD-11 chapter level, with T_obs_ redefined as the number of diseases in a chapter associated with at least two phthalates. Diseases and chapters were prioritized at *p* < 0.05.

### Prospective CTD validation of predicted phthalate-disease associations

To assess prospective support, predicted phthalate-disease associations were compared against CTD chemical-disease releases published between 29 May 2025 and 30 April 2026. Predictions were classified according to whether the corresponding association was subsequently reported in CTD as a curated chemical-disease relationship supported by direct evidence or as an inferred gene-based association.

### Mechanistic interpretation of predicted phthalate-disease associations

Following prioritization, predicted phthalate-disease associations were investigated using KE enrichment and constrained metapath analysis. KE enrichment was performed using the AOPfingerprintR package (Saarimäki et al. 2023), using genes involved in curated phthalate-gene and gene-disease associations contained within the KG. Enrichment was assessed against the complete set of human genes retrieved through biomaRt, and enriched KEs identified from both the chemical and disease sides of each predicted association were retained. For each significant phthalate-disease association, a metapath-constrained random walk was performed over the KG to reconstruct biologically ordered paths linking phthalate-associated perturbations to disease endpoints. Walks were initialized at the phthalate node and constrained to terminate at the corresponding disease node, with transitions restricted to paths connecting chemicals, genes, MIEs, KEs, AOs, and diseases. Propagation across the KE layer was permitted for up to nine consecutive KE-KE transitions, corresponding to the longest directed KE chain in the KG. A single PPI hop was allowed before entry into the AOP event layer. Failed and duplicate walks were removed (reasons for walk termination are shown in Supplementary Fig. 2). Transition probabilities integrated multiple evidence layers. Chemical-gene edges were weighted according to the number of supporting PubMed records reporting binding evidence. Gene-KE transitions optionally allowed a single intermediate gene-gene interaction when no direct connection to a MIE was available (Supplementary Fig. 3). Weights associated with MIEs, KEs, and AOs were derived from gene-set overlap between phthalate-associated genes and event-associated genes, with overlap scores increasing with both the number of shared genes and their Jaccard similarity. KE-KE and KE-AO transitions followed the directed relationships represented in the KG. Because AO-disease relationships were not directly represented in the KG, AO-disease connections were derived from the overlap between AO-associated and disease-associated genes and from PubMed co-citation evidence. This evidence was used to weight AO-disease transitions during path reconstruction. Thus, gene-overlap information contributed directly to the weighting of MIE-, KE-, AO-, and AO-disease-related transitions during path reconstruction. Event nodes received enrichment multipliers (×2 or ×3) when supported by phthalate-gene enrichment, gene-disease enrichment, or both (the latter receiving ×3). For gene-disease data derived from GWAS and Enrichr resources, a base weight of 1 was assigned, as no additional information was available to distinguish stronger from weaker gene-disease associations. At each step, the next node was sampled probabilistically according to the transition weights. Successful paths were scored using the cumulative sum of transition weights, and up to 100,000 unique paths were retained for each association (Supplementary Fig. 4).

AO-disease relationships recovered through reconstructed paths were characterized using three complementary evidence layers: gene-overlap support, assessed using Fisher’s exact test; bibliographic support based on PubMed co-citation; and topology-based support derived from constrained-metapath analysis. PubMed records were retrieved using MeSH descriptors previously assigned to AOs through a curated AO-to-MeSH mapping procedure reported by Schaffert et al. (2026) (Supplementary Fig. 5). Concordant support across evidence layers was used to prioritize AO-disease pairs (Supplementary Fig. 6). Phthalate-disease literature co-reporting was evaluated separately as contextual information and was not incorporated into path reconstruction or path scoring (Supplementary Fig. 7). For chapter-level mechanistic analyses, ICD-11 chapters were ranked according to the median score of reconstructed phthalate-disease paths, and the highest-ranking chapters were selected for KE-KE subnetwork analysis.

## Results and Discussion

### A mechanistic knowledge graph provides the molecular space for phthalate-disease discovery

Our AOP-enriched KG comprises 45,555 nodes and 7,084,133 edges, including 8,933 chemicals (53 phthalates), 30,173 genes, 5,480 diseases, and 969 KEs (Fig. 1A-C). Gene-gene interactions constituted the predominant edge class (6,063,556 edges), reflecting the gene-centered structure of the network (Fig. 1C).

**Fig. 1.**
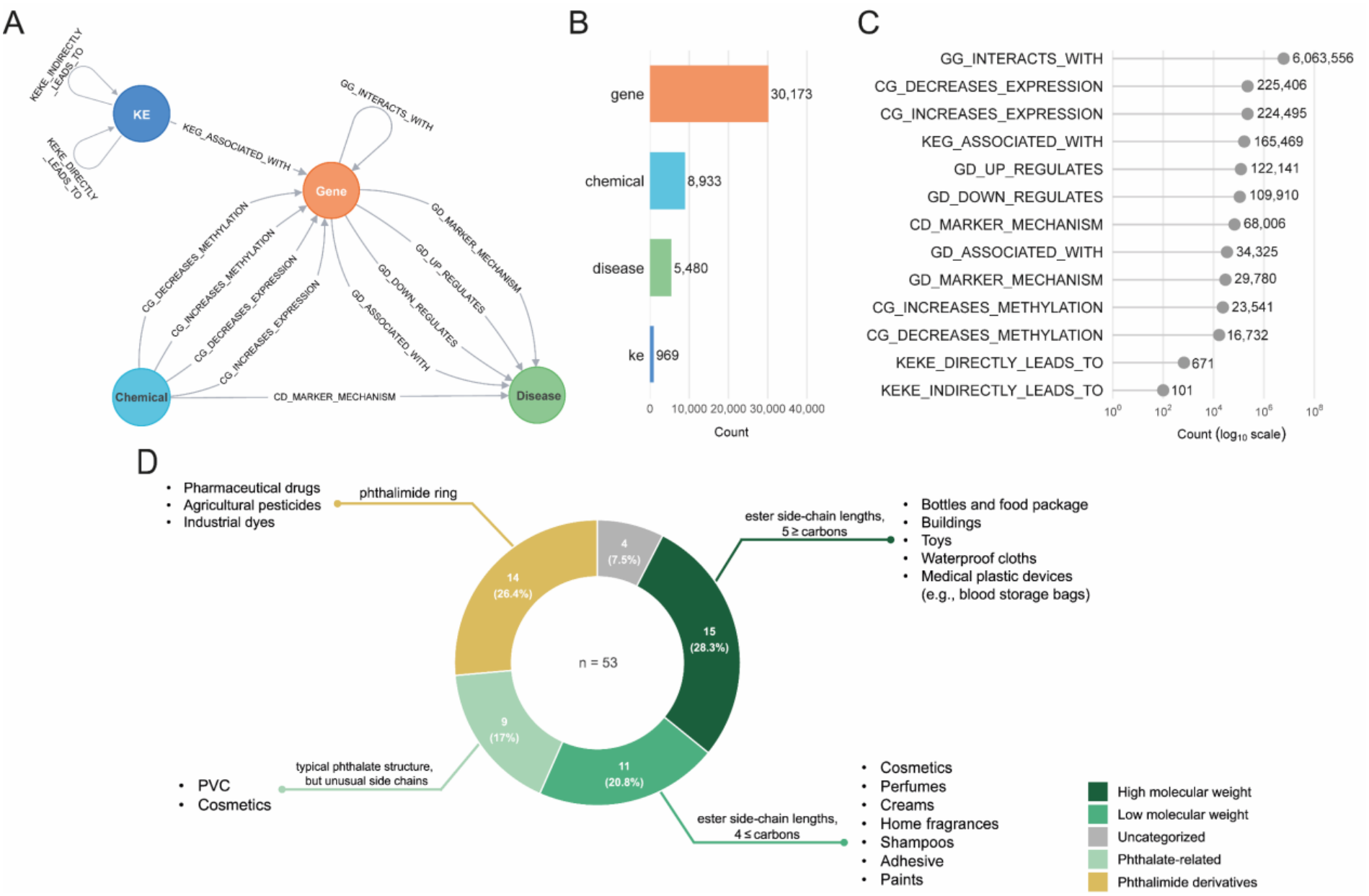
Structure and composition of the AOP-enriched toxicological knowledge graph. (A) Schematic representation of the KG showing the four node types (chemical, gene, KE, and disease) and their main relation types. (B) Numbers of nodes by entity type. (C) Number of edges by relation type shown on a log_10_ scale. (D) Composition of the phthalate layer. The 53 phthalates are grouped into five categories based on chemical characteristics and common use contexts.

We next analyzed the connectivity of 53 phthalates across the graph. Despite representing less than 1% of all chemical entities, phthalates showed broad network coverage, with 36 compounds connected to 2,513 genes through 2,921 phthalate-gene associations (8.3% of total genes), while 46 phthalates are linked to 289 diseases through 570 phthalate-disease associations (5.3% of total diseases) (Supplementary Fig. 8). Notably, phthalate-gene associations substantially outnumber phthalate-disease associations, suggesting that phthalate-induced molecular perturbations are considerably better characterized than their downstream disease consequences. From a network perspective, the resulting topological profile indicates that phthalates occupy a highly connected subnetwork within the KG, providing a molecular basis for identifying novel phthalate-disease relationships and tracing biologically plausible perturbation cascades from genes through KEs to disease phenotypes. To facilitate subgroup-level analyses and comparison of mechanistic patterns across related compounds, the 53 phthalates were grouped into five categories (Fig. 1D).

### Disease-domain enrichment and mechanistic prioritization of novel phthalate-disease associations

After training the KGE model to predict chemical-disease associations, performance on the test set was evaluated using ranking-based metrics, including mean reciprocal rank (MRR = 0.082), Hits@50 (0.386), and normalized discounted cumulative gain at 50 (NDCG@50 = 0.209) (Supplementary Table 3). Performance varied across ICD-11 chapters (Supplementary Table 6). For example, symptoms, signs or clinical findings not elsewhere classified (MRR = 0.100, Hits@50 = 0.479) and injury, poisoning or certain other consequences of external causes (MRR = 0.157, Hits@50 = 0.568) showed higher ranking performance than the overall test set. This variability suggested that model-derived prediction scores could be influenced by disease domain, motivating subsequent re-ranking to prioritize associations showing greater specificity to phthalates. For context, Gema et al. (2024) reported an MRR of 0.273 for TransE on the BioKG link-prediction benchmark, compared with an MRR of 0.082 for the chemical-disease prediction task in the present study. However, direct comparison is limited by differences in graph composition, evaluated relations, prediction tasks, and candidate spaces.

The resulting rankings consisted of candidate chemical-disease associations across the KG, of which 289,986 involved phthalates. To identify associations showing greater specificity to phthalates, phthalate-disease predictions were subsequently re-ranked using z-scores relative to non-phthalate chemicals and evaluated by permutation testing (Supplementary Fig. 9). Overall, 196 candidate phthalate-associated diseases met the statistical prioritization criteria. Of these, 32 (16.3%) were subsequently represented in later CTD releases as evidence-supported phthalate-associated diseases, whereas 139 (70.9%) appeared as CTD-inferred associations (Fig. 2A); 27 diseases were shared between the two categories (Fig. 2A). The later appearance of evidence-supported associations among these candidates suggests that the prioritization strategy captured disease outcomes that were subsequently linked to phthalate exposure in the literature.

**Fig. 2.**
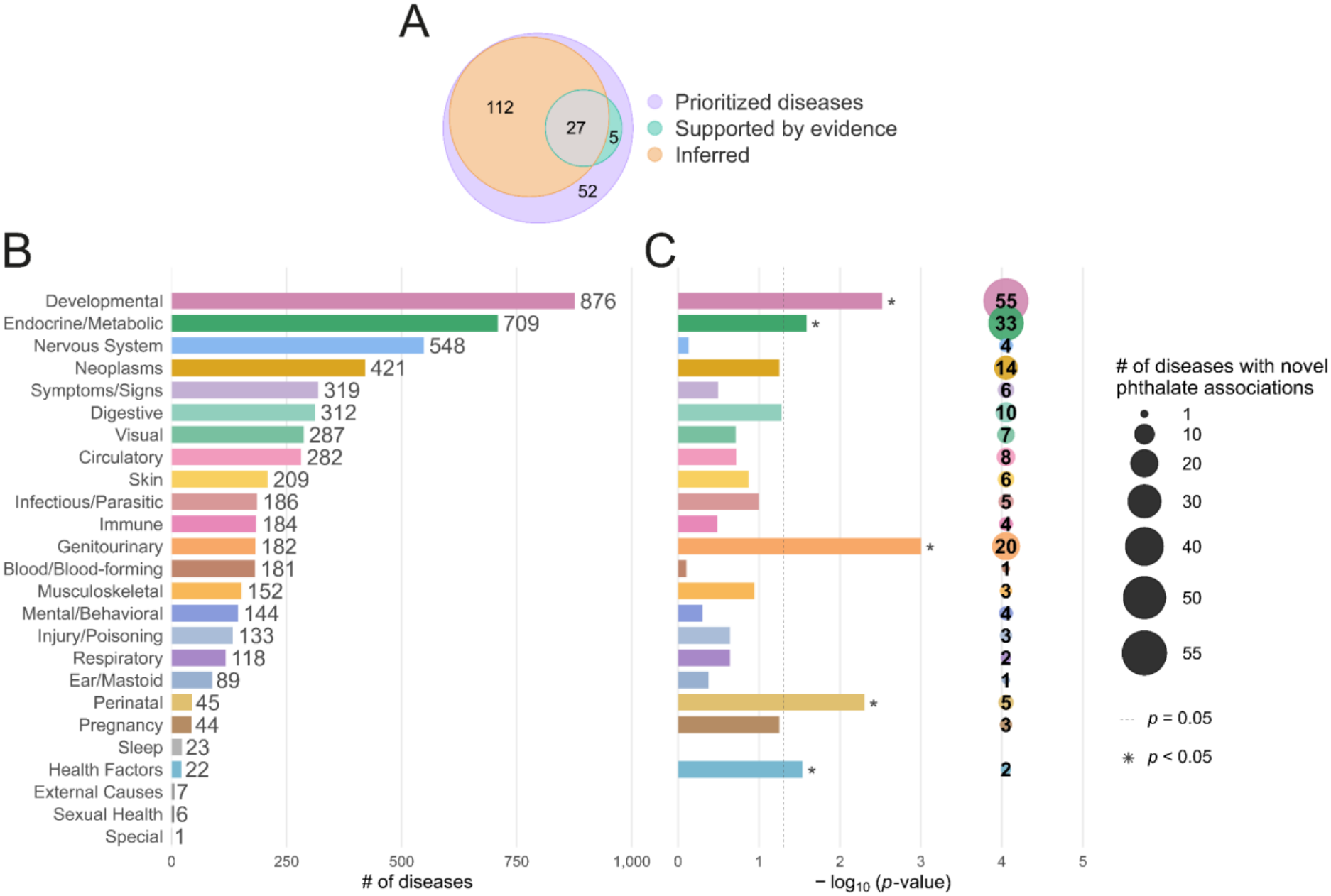
Disease-domain enrichment and follow-up evidence for prioritized phthalate-disease associations. (A) Diseases from prioritized phthalate-disease predictions that were subsequently represented in later CTD releases as evidence-supported or inferred associations. (B) Distribution of diseases across ICD-11 chapters in the KG. (C) Chapter-level enrichment of novel phthalate-disease associations. Bar length indicates − log_10_(*p*), bubble size indicates the number of significant phthalate-associated diseases, and asterisks denote *p* < 0.05. Colors denote ICD-11 chapters throughout. #, number of diseases.

Diseases in the KG covered most ICD-11 chapters, with developmental anomalies, endocrine and metabolic diseases, nervous system diseases, and neoplasms among the most represented (Fig. 2B). Chapter-level permutation testing of the prioritized phthalate-disease predictions showed a non-random distribution across ICD-11 chapters (Fig. 2C), with the strongest enrichments observed for diseases of the genitourinary system, developmental anomalies, conditions originating in the perinatal period, factors influencing health status, and endocrine, nutritional, or metabolic diseases. These enriched domains were consistent with previously reported reproductive, developmental, perinatal, and metabolic outcomes associated with phthalate exposure (Hlisníková et al. 2020, 2021; Mesquita et al. 2021; Almeida-Toledano et al. 2024). Chapter-level enrichment reflects the distribution of novel phthalate-disease predictions across disease domains and may partly reflect differences in the available evidence across phthalates and diseases. These predicted associations should therefore be interpreted as hypotheses for subsequent mechanistic investigation. Significant disease-level associations were retained for downstream analysis independently of chapter-level enrichment.

We next investigated whether biologically plausible molecular connections could be reconstructed for these phthalate-disease predictions. Individual predictions were examined by integrating KE enrichment, AO-disease relationships, and reconstructed mechanistic paths linking phthalates to the corresponding predicted diseases (Fig. 3). AO-disease relationships were further evaluated using gene-overlap significance and literature evidence. This reduced the prediction space to 418 AO-disease pairs spanning 31 phthalates and 80 diseases, corresponding to 1,420 explainable phthalate-disease associations (Supplementary Fig. 10). Comparison with subsequent CTD releases showed that 533 (37.5%) of these explainable associations were later represented in CTD, including 14 supported by curated evidence and 519 recovered through CTD gene-based inference (Supplementary Fig. 11). The remaining 887 predictions (62.5%) were absent from all examined CTD releases during the evaluation period (Supplementary Fig. 11). Although subsequent CTD representation does not directly validate the modeled marker/mechanism relation, it provides prospective support for the biological relevance of a substantial subset of the predicted associations.

**Fig. 3.**
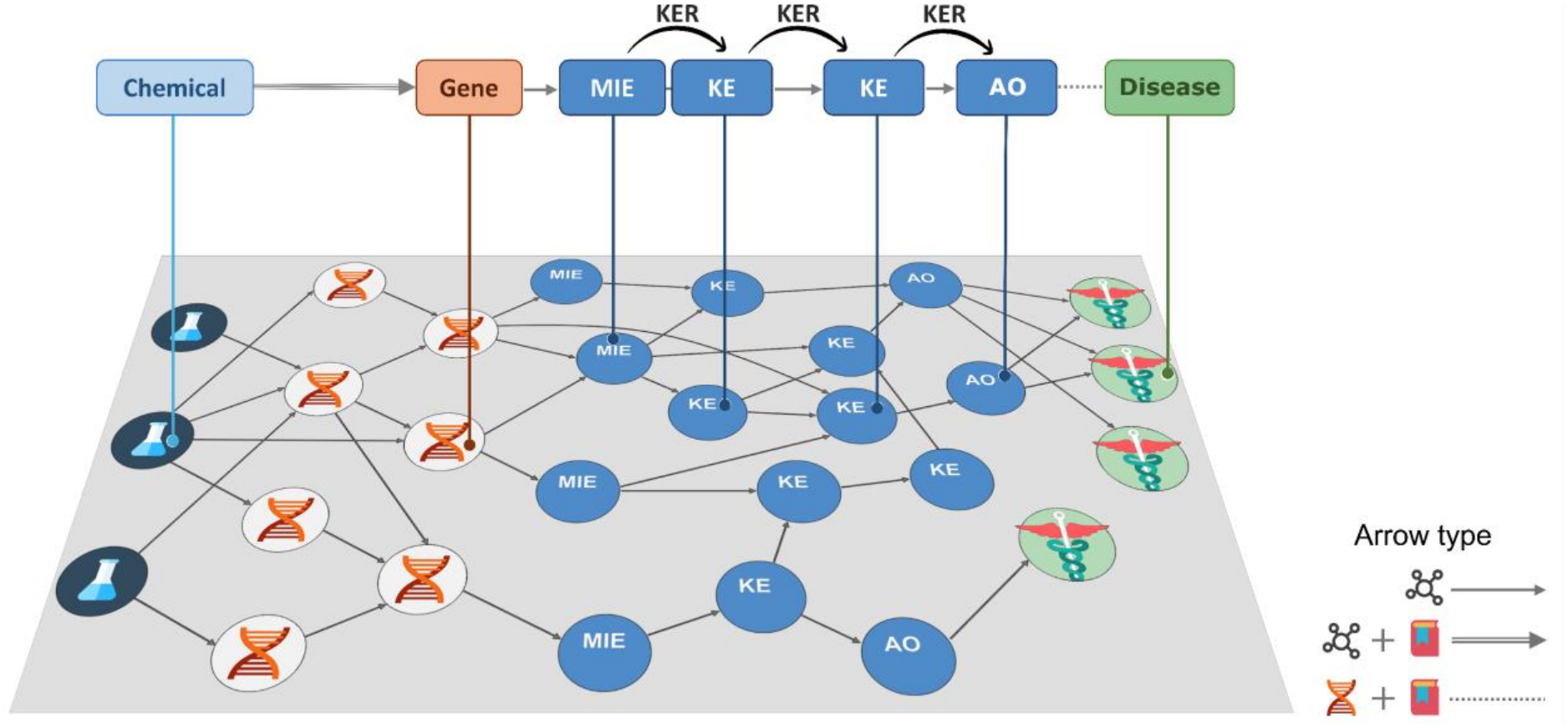
Representative mechanistic path reconstructed using the constrained metapath analysis. Node colors indicate entity types and arrow styles indicate evidence layers.

### Event-layer KE-KE networks reveal shared and group-specific mechanistic paths

To mechanistically contextualize the predicted phthalate-disease associations, we reconstructed candidate paths linking phthalates to prioritized diseases and derived the KE-KE subnetwork from the KE-KE relationships represented in these paths, focusing on disease chapters showing the highest mechanistic coverage in the path-score analysis: endocrine, nutritional or metabolic diseases; neoplasms; developmental anomalies; and mental, behavioural or neurodevelopmental disorders (Supplementary Figs. 12-14). Unlike conventional AOP-enrichment approaches, where molecular signatures are used to discover enriched mechanisms (Del Giudice et al. 2024; Maia et al. 2025; Serra et al. 2025b; D’Alessandro et al. 2026), predicted chemical-disease associations were first inferred through KG embeddings and subsequently interpreted through reconstructed event-level paths.

Three biologically relevant regions emerged from recurrent KE-KE relationships across multiple paths and were examined in detail, highlighting oxidative-stress-related convergence across phthalate groups, epigenetic mechanisms linked to developmental outcomes, and androgen-dependent processes consistent with known effects of phthalate exposure (Figs. 4-6). The complete set of reconstructed paths is provided in Supplementary File 4.

**Fig. 4.**
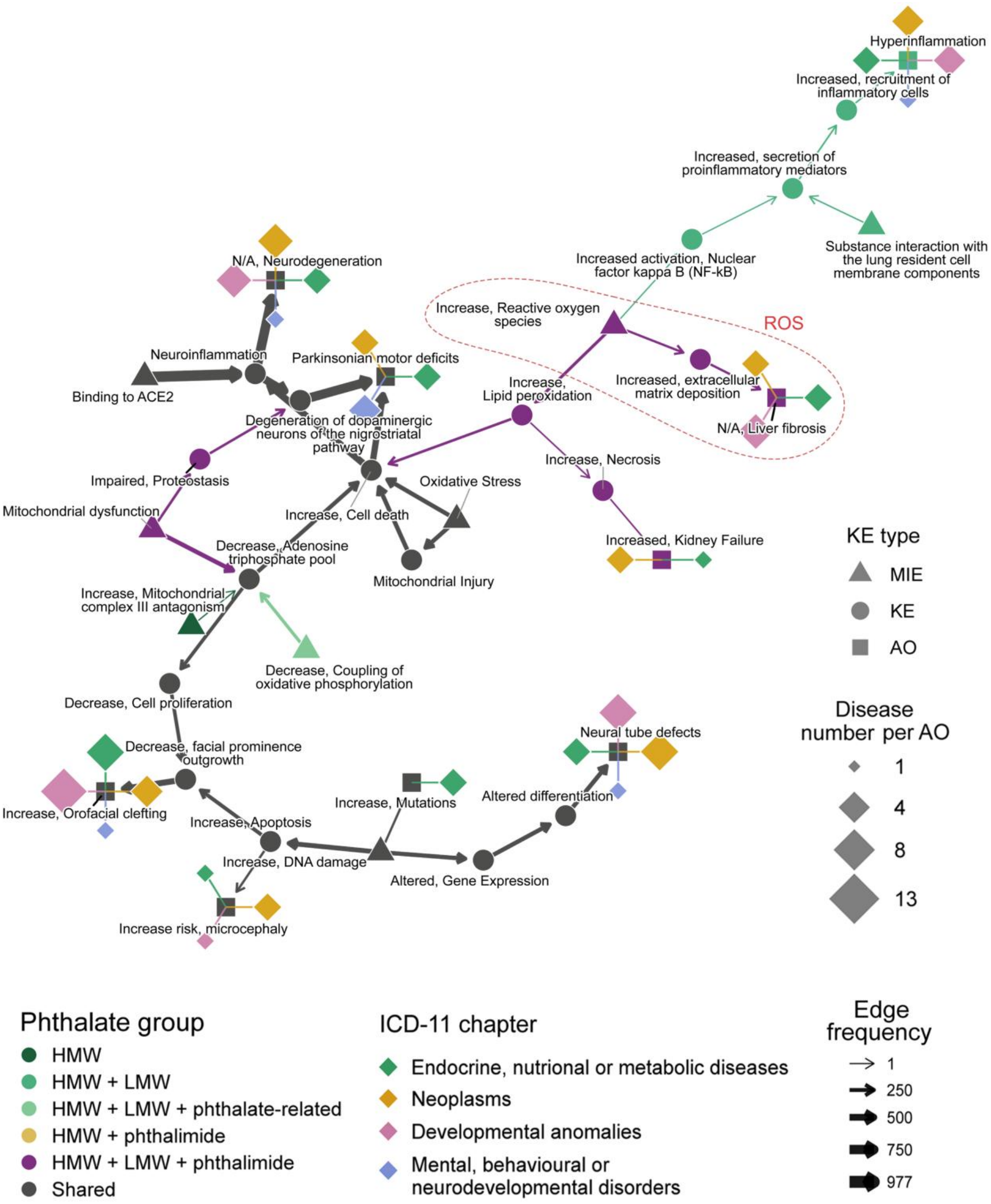
KE-KE subnetwork centered on oxidative stress and inflammatory processes. Node shape indicates event type, and node color indicates phthalate group. Disease chapters are represented as diamonds.

### Developmental, neurodegenerative, and inflammatory outcomes converge on a shared cross-chapter oxidative-stress-centered mechanistic core

The most interconnected region of the KE-KE subnetwork was characterized by convergence around oxidative-stress- and inflammation-related events (Fig. 4). This region comprised 20 distinct paths involving 28 chemicals spanning all phthalate groups and included 25 disease predictions across developmental, mental/behavioural, endocrine/metabolic, and neoplasm-related chapters.

ROS-related events occupied a central position in the network from which multiple biological pathways diverged. One path shared by HMW and LMW phthalates originated from interaction with lung resident cell membrane components, leading to increased secretion of pro-inflammatory mediators, recruitment of inflammatory cells, and hyperinflammation as the downstream AO (Event:1868). An alternative path involved ROS-dependent activation of NF-κB (Event:1172), converging on the same AO and illustrating how distinct initiating events produced a common inflammatory response. The most frequently identified mechanistic path proceeded through lipid peroxidation (Event:1445) and increased cell death (Event:1825), ultimately converging on neurodegenerative AOs, including neurodegeneration (Event:352) and Parkinsonian motor deficits (Event:896). A second recurrent path was centered on mitochondrial dysfunction (Event:177), a MIE represented across HMW, LMW, and phthalimide-derived compounds. In contrast, uncoupling of oxidative phosphorylation (Event:1446) was shared among HMW, LMW, and phthalate-related compounds but absent from phthalimide derivatives, whereas increased antagonism of mitochondrial complex III (Event:1542) was recovered only among HMW phthalates in the reconstructed KE-KE subnetwork, although this observation was supported by a single path. Regardless of their upstream origins, both routes converged on ATP depletion (Event:1771) and cell death (Event:1825) as common downstream events. Several developmental routes were also recovered. Reduced ATP availability was linked to decreased cell proliferation (Event:1821) and palatal-shelf outgrowth (Event:2041), culminating in orofacial clefting (Event:2042) as the AO. Other reconstructed developmental paths originated from DNA damage (Event:1194) as a MIE. One branch progressed through apoptosis (Event:1365) to the AOs orofacial clefting (Event:2042) and increased microcephaly risk (Event:1978), whereas another proceeded through altered gene expression (Event:1239) and altered differentiation (Event:1560), culminating in neural-tube defects (Event:1561) as the AO. In parallel, cell death promotes degeneration of dopaminergic neurons of the nigrostriatal pathway (Event:890), followed by neuroinflammation (Event:188), neurodegeneration (Event:352), and Parkinsonian motor deficits (Event:896).

Collectively, these observations identify oxidative stress as the central organizing process within this region. While several upstream initiating events remain phthalate-group-specific, most reconstructed paths converge before diverging into developmental, endocrine/metabolic, neurodegenerative, and neoplastic outcomes. This interpretation is consistent with evidence linking phthalate exposure to oxidative stress, congenital abnormalities, attention-deficit phenotypes, and neurodegenerative processes (Hlisníková et al. 2021; Brassea-Pérez et al. 2022; Li et al. 2024). The reconstructed paths provide a plausible mechanistic framework through which diverse phthalate-induced perturbations may connect to multiple disease outcomes.

### HDAC inhibition emerges as a shared developmental branch across phthalate groups

Developmental-anomaly predictions repeatedly converged on an epigenetic branch centered on HDAC inhibition, recovered by the same set of 12 chemicals distributed across all phthalate groups, making it one of the most broadly shared mechanistic signatures in the network (Fig. 5). In the reconstructed paths, HDAC inhibition converged on reduced neural crest cell migration, which occupied a central position linking upstream epigenetic perturbation to two downstream branches: craniofacial and cardiovascular developmental outcomes.

**Fig. 5.**
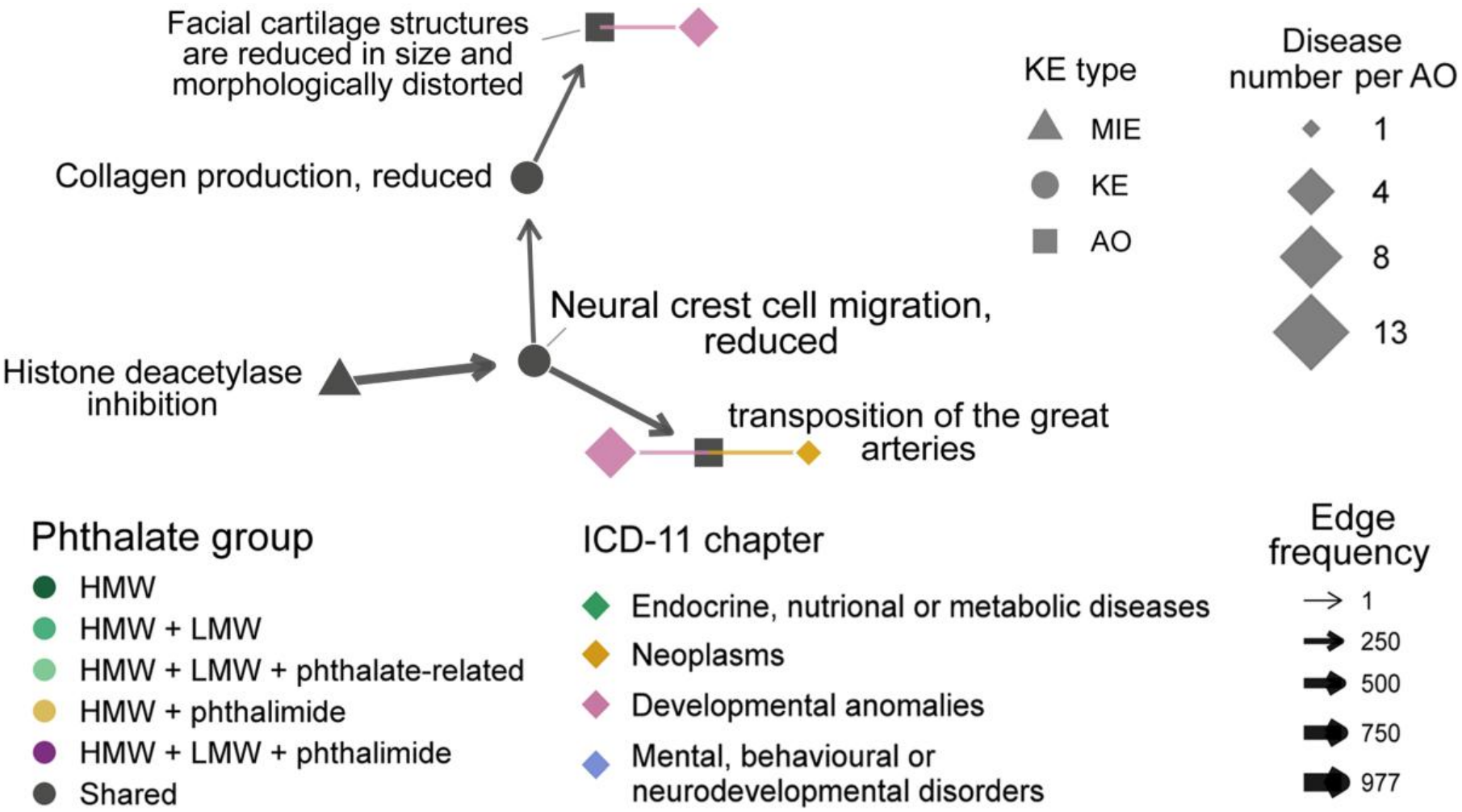
KE-KE subnetwork linking HDAC inhibition and impaired neural crest cell migration to developmental outcomes. Node shape indicates event type, and node color indicates phthalate group. Disease chapters are represented as diamonds.

The first branch followed a craniofacial-development axis and was consistent with AOP:274 “Histone deacetylase inhibition leads to impeded craniofacial development”, connecting impaired neural crest migration to altered cartilage development and craniofacial abnormalities. This AO (Event:1559) was associated with craniofacial abnormalities and craniosynostoses. The associated AO-disease gene overlap involved regulators of neural crest differentiation, extracellular matrix organization, craniofacial patterning, cartilage formation, and osteogenic development. A second branch was consistent with AOP:436 “Inhibition of RALDH2 causes reduced all-trans retinoic acid levels, leading to transposition of the great arteries” and linked impaired neural crest migration to transposition of the great arteries, thereby extending the developmental branch into cardiovascular outcomes. Transposition of the great arteries (Event:1970) was associated with multiple predictions related to developmental anomalies including craniofacial abnormalities, craniosynostoses, congenital diaphragmatic hernia, and tetralogy of Fallot. AO-disease gene overlap involved regulators of cardiac morphogenesis, left-right patterning, mesoderm specification, and embryonic development (Supplementary File 4).

Collectively, these findings place craniofacial, cardiovascular, and structural congenital abnormalities within a shared set of developmental paths organized around HDAC inhibition and impaired neural crest migration (Fig. 5). The recurrence of this branch across phthalate groups suggests that disruption of HDAC-regulated developmental programs may represent a common mechanistic route linking phthalate exposure to diverse congenital abnormalities. This interpretation is consistent with reported phthalate-associated alterations in histone acetylation, HDAC-related chromatin regulation, and developmental regulatory programs (Singh et al. 2025). Epidemiological studies have investigated potential associations between phthalate exposure and congenital heart defects, although findings remain inconsistent across populations and exposure-assessment strategies (Wang et al. 2013; Fazekas-Pongor et al. 2021; Li et al. 2024). Nevertheless, recent reviews likewise identify congenital heart defects as an important outcome for continued investigation in the context of endocrine-disrupting chemical exposure and developmental cardiotoxicity (Elhassan et al. 2024; Patel 2026).

### Altered androgen-dependent developmental effects connect reproductive and congenital abnormalities in phthalate-associated predictions

Among the AOs recovered in the reconstructed network, malformation, cryptorchidism-maldescended testis (Event:1616) was associated with more developmental anomalies than any other AO identified in this analysis, spanning reproductive, craniofacial, cardiovascular, neurodevelopmental, ocular, and endocrine abnormalities (Fig. 6). This AO is part of AOP:288, in which decreased androgen receptor activation leads to impaired inguinoscrotal testicular descent and ultimately cryptorchidism. Within the reconstructed network, this androgen-dependent pathway was associated with reproductive anomalies and multiple congenital malformations.

**Fig. 6.**
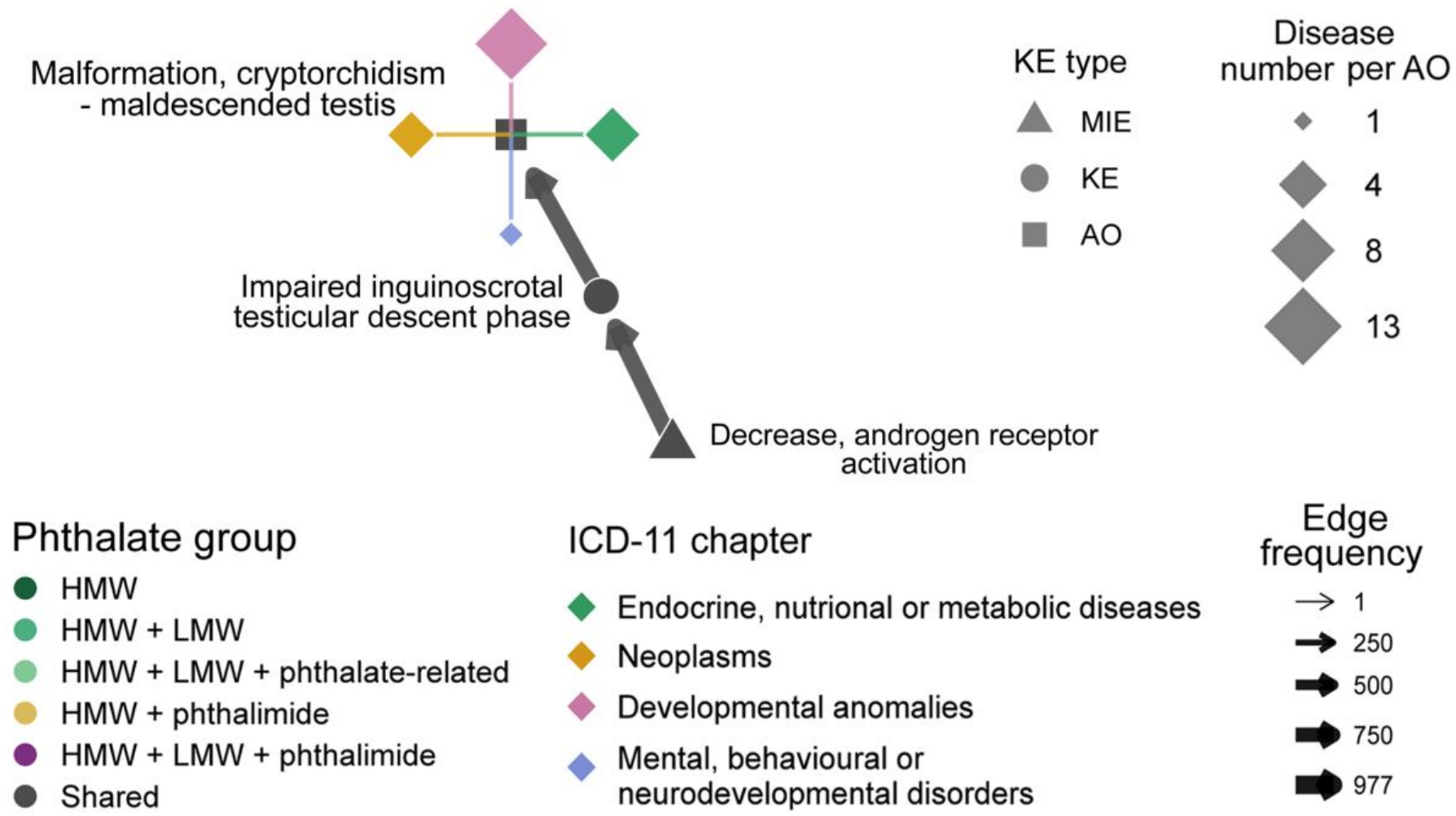
KE-KE subnetwork involving androgen-dependent developmental processes and reproductive and congenital outcomes. Node shape indicates event type, and node color indicates phthalate group. Disease chapters are represented as diamonds.

The reproductive branch of this path encompassed cryptorchidism, disorder of male sex development, sexual infantilism, and precocious puberty. Shared genes across these outcomes were associated with androgen signaling, steroid hormone biosynthesis, gonadal differentiation, testicular descent, as well as neuroendocrine regulation of pubertal timing. The same branch extended toward multiple congenital abnormalities involving distinct developmental processes. Several of these outcomes, including craniofacial abnormalities and craniosynostoses, were likewise recovered within the HDAC-neural crest branch described above. This pathway was additionally associated with genes involved in craniofacial patterning, skeletal morphogenesis, and embryonic development, including neural tube formation and eye morphogenesis. Developmental links further extended to congenital diaphragmatic hernia and tetralogy of Fallot, two outcomes that were likewise recovered within the HDAC-centered developmental branch. Shared genes across these outcomes were associated with tissue morphogenesis and mesoderm-derived organ development (Supplementary File 4).

Unlike the HDAC-neural crest branch, which was organized around epigenetic regulation and neural crest migration, this branch was centered on androgen-dependent developmental processes. Nevertheless, this network-level convergence highlights androgen-regulated developmental processes as a candidate context connecting phthalate exposure to reproductive and congenital abnormalities. This interpretation is consistent with the well-established anti-androgenic activity reported for several phthalates and with epidemiological evidence linking phthalate exposure to alterations in male reproductive development, including cryptorchidism, pubertal development, testosterone regulation, and other androgen-dependent outcomes (Radke et al. 2018).

## Conclusions

This study presents an AOP-enriched KG for predicting phthalate-disease associations and providing mechanistic interpretation. By integrating chemical-gene interactions, disease-associated molecular information, PPIs, and AOP-relevant event structure into a unified representation, the approach places predicted phthalate-disease associations within a biologically coherent mechanistic context and enables molecular connections between chemical exposure and disease outcomes to be systematically explored.

Applied to phthalates, the analysis explained 1,420 phthalate-disease predictions across 31 phthalates and 80 diseases, with the strongest mechanistic support observed for developmental anomalies, neoplasms, endocrine diseases, and mental disorders. Constrained metapath analysis and the resulting KE-KE subnetwork uncovered both shared and group-specific mechanistic paths, including a recurrent core centered on inflammatory signaling and oxidative stress. Importantly, this organization emerged from the convergence of multiple reconstructed phthalate-disease paths and was not explicitly encoded within the individual source resources, illustrating how the explainability analysis can reveal recurring biological mechanisms across predicted associations.

To contextualize these predictions, we compared them with later CTD releases. Some predicted associations appeared there only as inferred relations, including cases classified as therapeutic rather than marker/mechanism. Although these annotations do not necessarily confirm the specific relationship modeled in our KG, their subsequent representation in CTD suggests that the framework may capture molecular perturbations relevant to the corresponding chemical-disease associations.

As with any knowledge-driven approach, both prediction and mechanistic reconstruction depend on the scope and quality of the underlying resources, curated literature, and available AOP annotations. Reconstructed paths integrate multiple evidence layers represented within the KG and may connect relationships supported under different experimental settings and biological conditions, without necessarily implying that all connected events occur within a single biological context. Uneven or incomplete representation of phthalates, diseases, and molecular events may therefore influence which associations are prioritized and which mechanistic connections can be reconstructed. Consequently, underrepresented phthalates or disease endpoints should not be interpreted as lacking toxicological relevance, as incomplete characterization of the underlying association may limit both prediction and mechanistic interpretation.

By connecting prioritized phthalate-disease associations to enriched KEs and constrained metapath-based explanations, the framework enables mechanistically grounded hypothesis generation while providing biological context for previously uncharacterized chemical-disease relationships. More broadly, these findings demonstrate how graph-based toxicological modeling can support chemical safety assessment by linking prediction to mechanistic interpretation across multiple layers of toxicological evidence.

## Supplementary Information

Supplementary File 1. This file contains supplementary methods and supplementary figures. Supplementary File 2. ICD-11 chapter assignments for MeSH disease terms generated using the WHO ICD-11 API (release 2023-01, MMS linearization). Supplementary File 3. Manual ICD-11 chapter assignments for MeSH disease terms not mapped by the WHO ICD-11 API. Supplementary File 4. CSV file containing all reconstructed paths identified in the constrained metapath-based analysis. Supplementary Table 1. Overview of the knowledge graph structure. Supplementary Table 2. Distribution of triples across dataset splits used for link prediction. Supplementary Table

1. Link prediction performance for the chemical-disease prediction task. Supplementary Table 4. Link prediction performance stratified by ICD-11 chapter in the training set. Supplementary Table 5. Link prediction performance stratified by ICD-11 chapter in the validation set. Supplementary Table 6. Link prediction performance stratified by ICD-11 chapter in the test set.

## Author Information

### Faculty of Medicine and Health Technology, Tampere University, Tampere, Finland

Giorgia Ciancaleoni, Michele Fratello, Lorenzo Campini, Marcella Torres Maia, Alexandra Schaffert, Angela Serra, Dario Greco

### Division of Pharmaceutical Biosciences, Faculty of Pharmacy, University of Helsinki, Helsinki, Finland

Giorgia Ciancaleoni, Angela Serra, Dario Greco

### Tampere Institute for Advanced Study, Tampere University, Tampere, Finland

Alexandra Schaffert

## Contributions

CRediT authorship contribution statement: G.C.: Data curation, Formal analysis, Software, Investigation, Validation, Methodology, Visualization, Writing – original draft, Writing – review & editing. M.F.: Conceptualization, Supervision, Methodology, Writing – original draft, Writing – review & editing. L.C.: Data curation, Software, Writing – review & editing. M.T.M.: Data curation, Writing – review & editing. A.Sch.: Data curation, Writing – review & editing. A.Se.: Conceptualization, Project administration, Supervision, Methodology, Writing – original draft, Writing – review & editing. D.G.: Conceptualization, Resources, Funding acquisition, Project administration, Supervision, Writing – review & editing.

## Data Availability

Source data were obtained from CTD chemical-disease, chemical-gene, and gene-disease report releases dated 30 July 2024, 28 August 2024, and 28 August 2024, respectively; from UKS, which integrates Ensembl GRCh38, HIPPIE (downloaded 28 October 2019), HitPredict (downloaded 4 November 2019), KEGG (downloaded 8 December 2019), and STRING (downloaded 23 February 2020); from AOP-Wiki key event relationships (AOP-Wiki 2022 release); from the curated human-relevant KE-gene annotations provided by Saarimäki et al. (2023) (Genes_to_KEs.txt, Zenodo DOI: 10.5281/zenodo.7980953); and from disease-gene association resources integrated within UKS, including GWAS-derived disease-gene associations (downloaded 15 March 2022) and Enrichr disease-gene signatures (Disease_Perturbations_from_GEO_up and Disease_Perturbations_from_GEO_down; downloaded 15 March 2022). CTD chemical-disease releases dated 29 May 2025, 30 June 2025, 30 July 2025, 27 August 2025, 6 January 2026, 26 February 2026, 31 March 2026, and 30 April 2026 were used for prospective validation. Reuse of CTD-derived content remains subject to CTD terms of use and citation requirements.

## Ethics approval

This study used publicly available data sources and did not involve human participants, patient data, animals, or experimental biological materials. Ethical approval was therefore not required.

## References

Akanbi CA, Rotimi DE, Ojo AB, Ojo OA (2025) Endocrine-disrupting chemicals (EDCs) and epigenetic regulation in embryonic development: Mechanisms, impacts, and emerging trends. Toxicol Rep 14:101885. 10.1016/j.toxrep.2024.101885

Almeida-Toledano L, Navarro-Tapia E, Sebastiani G, et al (2024) Effect of prenatal phthalate exposure on fetal development and maternal/neonatal health consequences: A systematic review. Sci Total Environ 950:175080. 10.1016/j.scitotenv.2024.175080

Ankley GT, Bennett RS, Erickson RJ, et al (2009) Adverse outcome pathways: A conceptual framework to support ecotoxicology research and risk assessment. Environ Toxicol Chem 29:730–741. 10.1002/etc.34

Barabási A-L, Gulbahce N, Loscalzo J (2011) Network medicine: a network-based approach to human disease. Nat Rev Genet 12:56–68. 10.1038/nrg2918

Bordes A, Usunier N, Garcia-Duran A, et al (2013) Translating Embeddings for Modeling Multi-relational Data. Adv Neural Inf Process Syst 26 2787–2795

Brassea-Pérez E, Hernández-Camacho CJ, Labrada-Martagón V, et al (2022) “Oxidative stress induced by phthalates in mammals: State of the art and potential biomarkers.” Environ Res 206:112636. 10.1016/j.envres.2021.112636

Broscheit S, Ruffinelli D, Kochsiek A, et al (2020) LibKGE - A knowledge graph embedding library for reproducible research. In: Proceedings of the 2020 Conference on Empirical Methods in Natural Language Processing: System Demonstrations. Association for Computational Linguistics, Online, pp 165–174

D’Alessandro N, Mannino L, Del Giudice G, et al (2026) AOP-Based Analysis of Curated Transcriptomic Data Reveals a Context-Dependent Core Mechanism of PFAS-Induced Liver Steatosis. Environ Sci Technol 60:21495–21509. 10.1021/acs.est.6c02707

Davis AP, Wiegers TC, Sciaky D, et al (2025) Comparative Toxicogenomics Database’s 20th anniversary: update 2025. Nucleic Acids Res 53:D1328–D1334. 10.1093/nar/gkae883

Del Giudice G, Serra A, Pavel A, et al (2024) A Network Toxicology Approach for Mechanistic Modelling of Nanomaterial Hazard and Adverse Outcomes. Adv Sci 11:2400389. 10.1002/advs.202400389

Elhassan YH, Alahmadi F, Albadawi EA, et al (2024) The Relationship Between Maternal Exposure to Endocrine-Disrupting Chemicals and the Incidence of Congenital Heart Diseases: A Systematic Review and Meta-Analysis. Metabolites 14:709. 10.3390/metabo14120709

European Food Safety Authority (EFSA), Anastassiadou M, Arena M, et al (2021) Peer review of the pesticide risk assessment of the active substance phosmet. EFSA J 19:6237. 10.2903/j.efsa.2021.6237

Fazekas-Pongor V, Fekete M, Csáky-Szunyogh M, et al (2021) Parental occupational exposure and congenital heart diseases in a Hungarian case–control study. Int Arch Occup Environ Health 94:515–527. 10.1007/s00420-020-01589-4

Fernandes GFS, Lopes JR, Dos Santos JL, Scarim CB (2023) Phthalimide as a versatile pharmacophore scaffold: Unlocking its diverse biological activities. Drug Dev Res 84:1346–1375. 10.1002/ddr.22094

Gema AP, Grabarczyk D, De Wulf W, et al (2024) Knowledge graph embeddings in the biomedical domain: are they useful? A look at link prediction, rule learning, and downstream polypharmacy tasks. Bioinforma Adv 4:vbae097. 10.1093/bioadv/vbae097

Giuliani A, Zuccarini M, Cichelli A, et al (2020) Critical Review on the Presence of Phthalates in Food and Evidence of Their Biological Impact. Int J Environ Res Public Health 17:5655. 10.3390/ijerph17165655

Hlisníková H, Petrovičová I, Kolena B, et al (2020) Effects and Mechanisms of Phthalates’ Action on Reproductive Processes and Reproductive Health: A Literature Review. Int J Environ Res Public Health 17:6811. 10.3390/ijerph17186811

Hlisníková H, Petrovičová I, Kolena B, et al (2021) Effects and mechanisms of phthalates’ action on neurological processes and neural health: a literature review. Pharmacol Rep 73:386–404. 10.1007/s43440-021-00215-5

Holland M (2018) Socio-economic assessment of phthalates. OECD Publishing, Paris

Kazemi Z, Aboutaleb E, Shahsavani A, et al (2022) Evaluation of pollutants in perfumes, colognes and health effects on the consumer: a systematic review. J Environ Health Sci Eng 20:589–598. 10.1007/s40201-021-00783-x

Li N, Kang H, Liu Z, et al (2024) Association of maternal phthalates exposure and metabolic gene polymorphisms with congenital heart diseases: a multicenter case-control study. BMC Pregnancy Childbirth 24:167. 10.1186/s12884-024-06343-z

Maia MT, Fratello M, Del Giudice G, et al (2025) Nanomaterial grouping: Unraveling the relationship of induced mechanisms and potency at a temporal scale. Nano Today 61:102639. 10.1016/j.nantod.2025.102639

Mesquita I, Lorigo M, Cairrao E (2021) Update about the disrupting-effects of phthalates on the human reproductive system. Mol Reprod Dev 88:650–672. 10.1002/mrd.23541

National Research Council C on the HR (2008) Phthalates and Cumulative Risk Assessment The Task Ahead. National Academies Press, Washington

Patel J (2026) Environmental Contaminants and Congenital Heart Defects: Focus on PFAS, PAHs, and Other Emerging Exposures. Clin Chem 72:133–139. 10.1093/clinchem/hvaf158

Pavel A, Del Giudice G, Federico A, et al (2021) Integrated network analysis reveals new genes suggesting COVID-19 chronic effects and treatment. Brief Bioinform 22:1430–1441. 10.1093/bib/bbaa417

Phipson B, Smyth GK (2010) Permutation p-values should never be zero: calculating exact p-values when permutations are randomly drawn. Stat Appl Genet Mol Biol 9:. 10.2202/1544-6115.1585

Radke EG, Braun JM, Meeker JD, Cooper GS (2018) Phthalate exposure and male reproductive outcomes: A systematic review of the human epidemiological evidence. Environ Int 121:764–793. 10.1016/j.envint.2018.07.029

Ratajczak F, Joblin M, Ringsquandl M, Hildebrandt M (2022) Task-driven knowledge graph filtering improves prioritizing drugs for repurposing. BMC Bioinformatics 23:84. 10.1186/s12859-022-04608-y

Romano JD, Hao Y, Moore JH, Penning TM (2022) Automating Predictive Toxicology Using ComptoxAI. Chem Res Toxicol 35:1370–1382. 10.1021/acs.chemrestox.2c00074

Romano JD, Truong V, Kumar R, et al (2024) The Alzheimer’s Knowledge Base: A Knowledge Graph for Alzheimer Disease Research. J Med Internet Res 26:e46777. 10.2196/46777

Saarimäki LA, Fratello M, Pavel A, et al (2023) A curated gene and biological system annotation of adverse outcome pathways related to human health. Sci Data 10:409. 10.1038/s41597-023-02321-w

Schaffert A, Fratello M, Kangas K, et al (2026) Integrating Semantic Retrieval, LLM-based Refinement, and Structured Expert Curation for Scalable AOP Gene Mapping. bioRxiv. 10.64898/2026.06.25.734475

Serra A, Fratello M, Federico A, Greco D (2025a) An update on knowledge graphs and their current and potential applications in drug discovery. Expert Opin Drug Discov 20:599–619. 10.1080/17460441.2025.2490253

Serra A, Fratello M, Migliaccio G, et al (2025b) BMDx2: A Tool for Integrating Toxicogenomics-Based Dose-Dependency Analysis and AOP-Based Mechanistic Insights. Small Methods 9:e01728. 10.1002/smtd.202501728

Singh A, Khan G N, Choudhury M, et al (2025) Phthalates and epigenetics: An emerging public health concern. Curr Res Toxicol 9:100267. 10.1016/j.crtox.2025.100267

Wang C, Xie L, Zhou K, et al (2013) Increased Risk for Congenital Heart Defects in Children Carrying the ABCB1 Gene C3435T Polymorphism and Maternal Periconceptional Toxicants Exposure. PLoS ONE 8:e68807. 10.1371/journal.pone.0068807

Wang Y, Zhu H, Kannan K (2019) A Review of Biomonitoring of Phthalate Exposures. Toxics 7:21. 10.3390/toxics7020021

Zhu Z, Yang J, Li X, et al (2025) R-APEX: A Knowledge Graph–Based Platform for the Elucidation of the Toxicological Mechanisms of Ambient Particulate Matter. Adv Intell Syst 7:2500036. 10.1002/aisy.202500036

