## Supplementary file 1 for "An AOP-Enriched Knowledge Graph Predicts Novel Human Phthalate-Disease Associations and Explains Their Molecular Mechanisms"

[*] **Corresponding authors:** Dario Greco (dario.greco@tuni.fi) and Angela Serra (angela.serra@tuni.fi)


#### Link prediction evaluation

Only tail prediction was evaluated, where the objective is to identify the correct disease $t$ associated with a chemical $h$ through relation $r$. Let: $Q = \{(h, r, ?) \mid \langle h, r, t \rangle \in test\ set\}$ denote the set of evaluation queries, and let $rank\ (q)$ represent the rank assigned to the true disease for query $q$. position of the true tail entity in the list of candidate diseases scored by the model. Link-prediction performance was evaluated using Mean Rank, Mean Reciprocal Rank, and Hits@$K$.

#### Evaluation metrics

Mean Rank (MR) measures the average rank assigned to the true disease across evaluation queries. Lower values indicate better performance.

$$MR = \frac{1}{|Q|} \sum_{q \in Q} rank\ (q)$$

Mean Reciprocal Rank (MRR) averages the reciprocal rank of the true disease across evaluation queries, assigning greater weight to highly ranked predictions. Higher values indicate better performance.

$$MRR = \frac{1}{|Q|} \sum_{q \in Q} \frac{1}{rank\ (q)}$$

Hits@$K$ quantifies the proportion of queries for which the true disease is ranked within the top $K$ predictions. Higher values indicate better performance.

$$Hits@K = \frac{1}{|Q|} \sum_{q \in Q} [rank\ (q) \leq K]$$

Precision@$K$ evaluates the accuracy of the top-$K$ predictions, measuring the proportion of relevant associations among the retrieved candidates.

$$Precision@K = \frac{1}{|Q|} \sum_{q \in Q} \frac{TP_q(K)}{K}$$

Recall@$K$ measures the model's ability to recover true associations within the top-$K$ predictions.

$$Recall@K = \frac{1}{|Q|} \sum_{q \in Q} \frac{TP_q(K)}{N_q}$$

F1-score@$K$ combines Precision@$K$ and Recall@$K$ through their harmonic mean.

$$F1-score@K = \frac{2 \times Precision@K \times Recall@K}{Precision@K + Recall@K}$$

Normalized Discounted Cumulative Gain (NDCG@K) evaluates ranking quality while accounting for the positions of correctly predicted associations in the ranked list, using binary relevance scores ($\mathrm{rel_i} \in \{0, 1\}$).

$$DCG_q@K = \sum_{i=1}^{K} \frac{rel_i}{log_2(i + 1)}$$

$$IDCG_q@K = \sum_{i=1}^{min(N_q, K)} \frac{rel_i}{log_2(i + 1)}$$

$$NDCG_q@K = \frac{1}{|Q|} \sum_{q \in Q}^{min(N_q, K)} \frac{DCG_q@K}{IDCG_q@K}$$

### Supplementary Figures

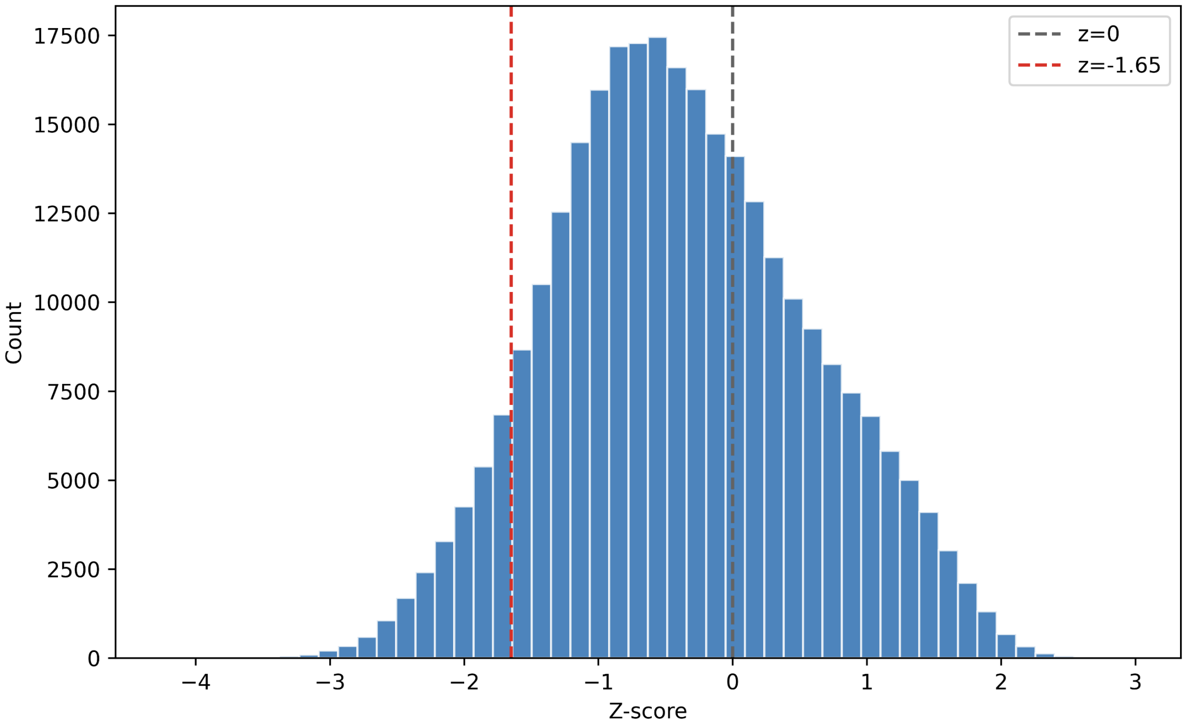



**Supplementary Fig. 1.** Distribution of phthalate-disease z-scores. Associations with z-scores $\leq -1.65$ were considered phthalate-specific and retained for downstream analyses.

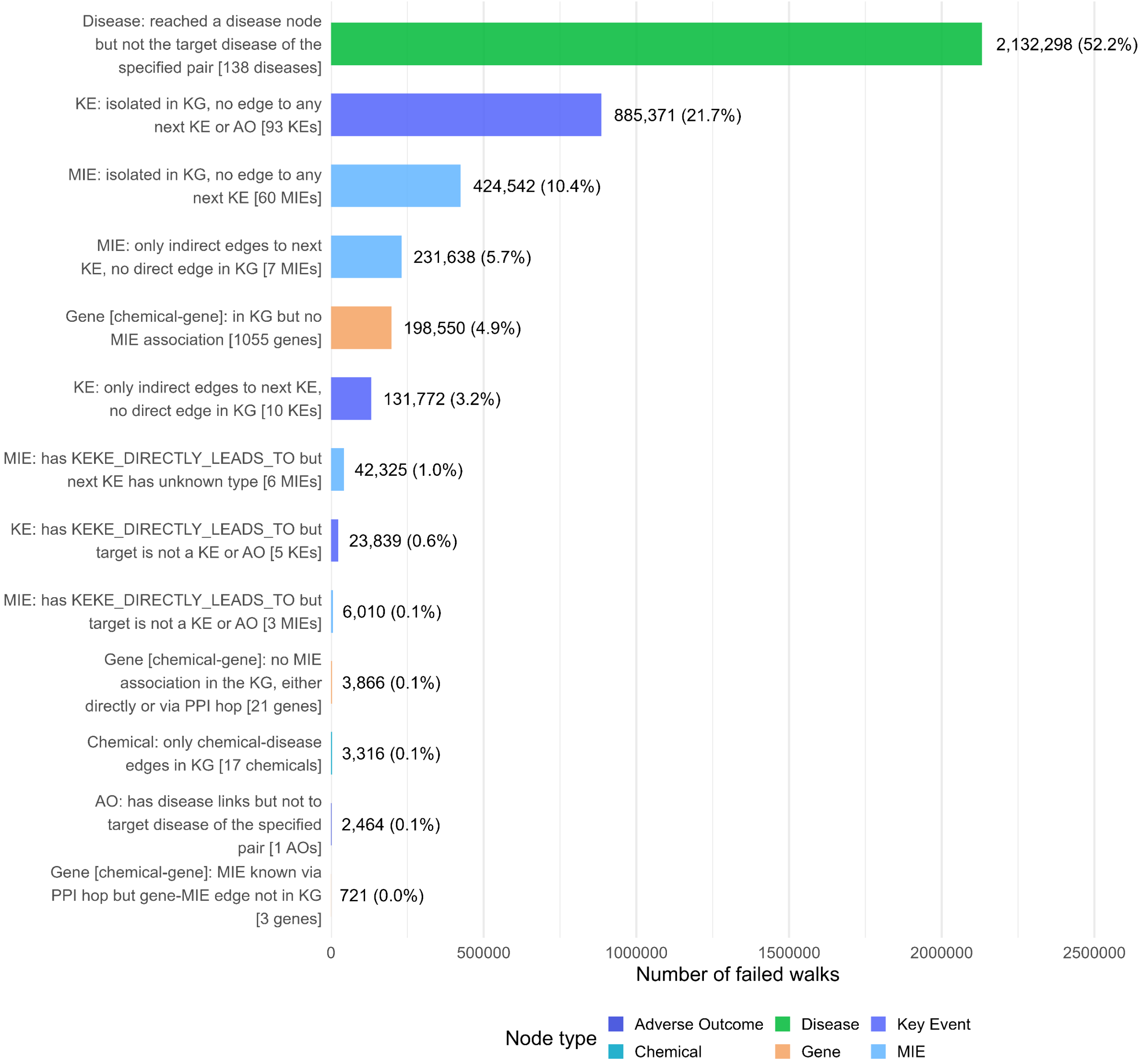


**Supplementary Fig. 2.** Reasons for random-walk termination. Bar length indicates the number of failed random walks. Colors denote node types. Labels on the y-axis indicate the corresponding termination condition; numbers in brackets represent the number of unique entities involved.

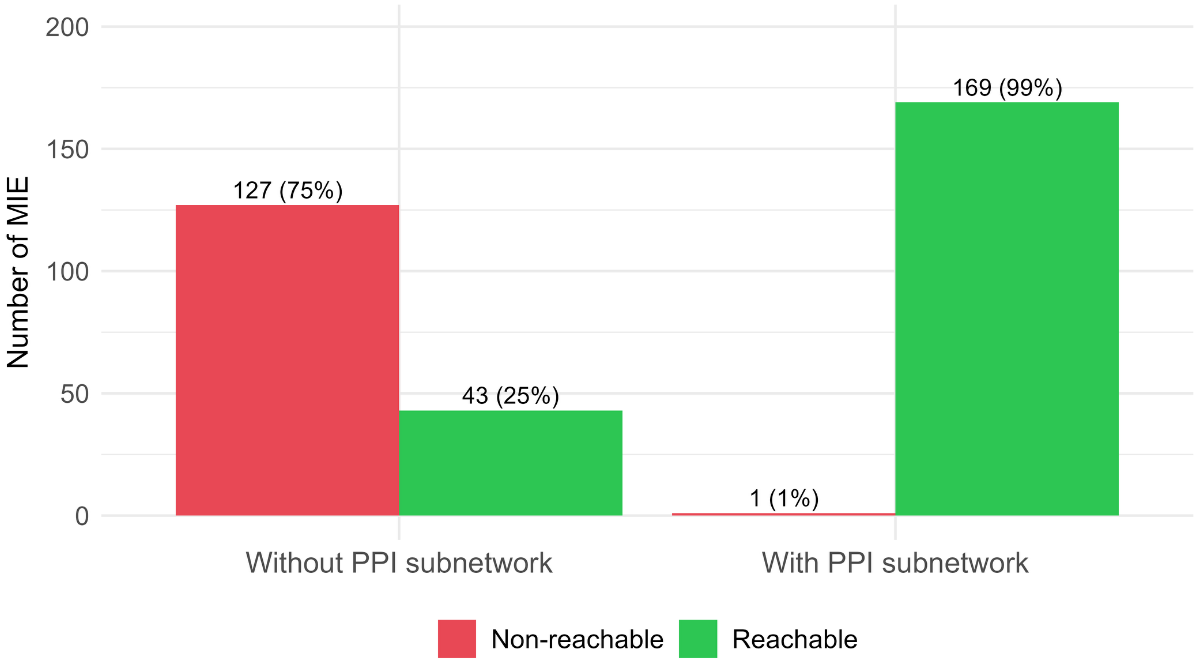


**Supplementary Fig. 3**. Contribution of the PPI subnetwork to MIE connectivity. Of the 170 MIEs linked to genes in the KG, only 43 (25%) were directly reachable from phthalate-binding genes. Without this additional layer, 75% phthalate-associated chemical-gene MIEs would be unreachable by the random-walk analysis, preventing reconstruction of mechanistic paths. Inclusion of the PPI subnetwork restored the missing connectivity, enabling random walks to recover 126 previously inaccessible MIEs for 22 phthalates through 4,329 intermediate PPI genes.

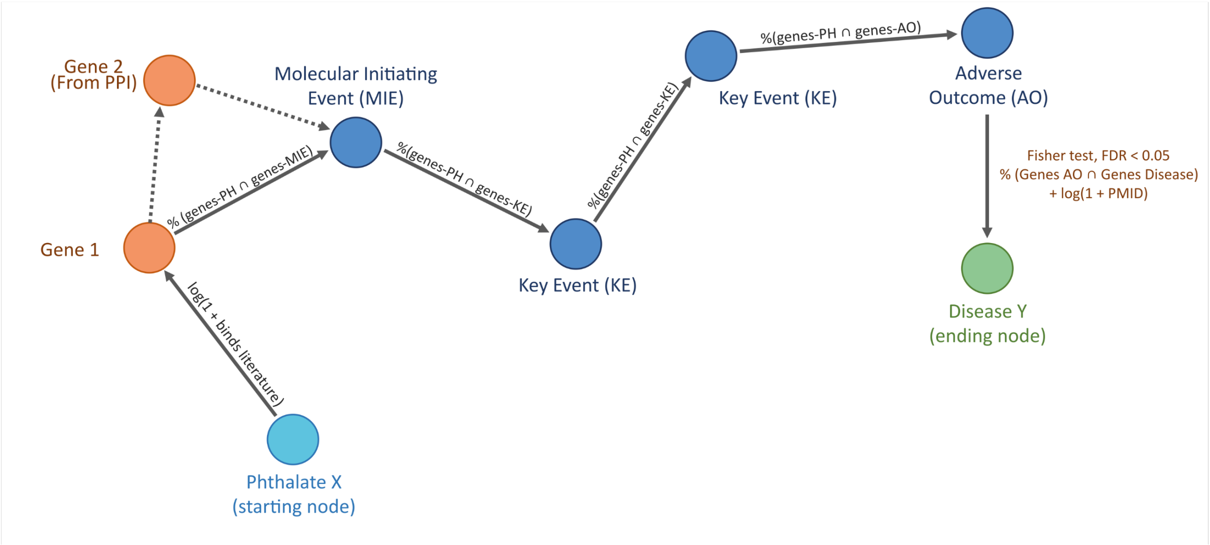


**Supplementary Fig. 4**. Example of a reconstructed phthalate-disease path. Edge weights reflect the evidence layers incorporated into the constrained-metapath framework. Path scores correspond to the cumulative sum of edge weights.

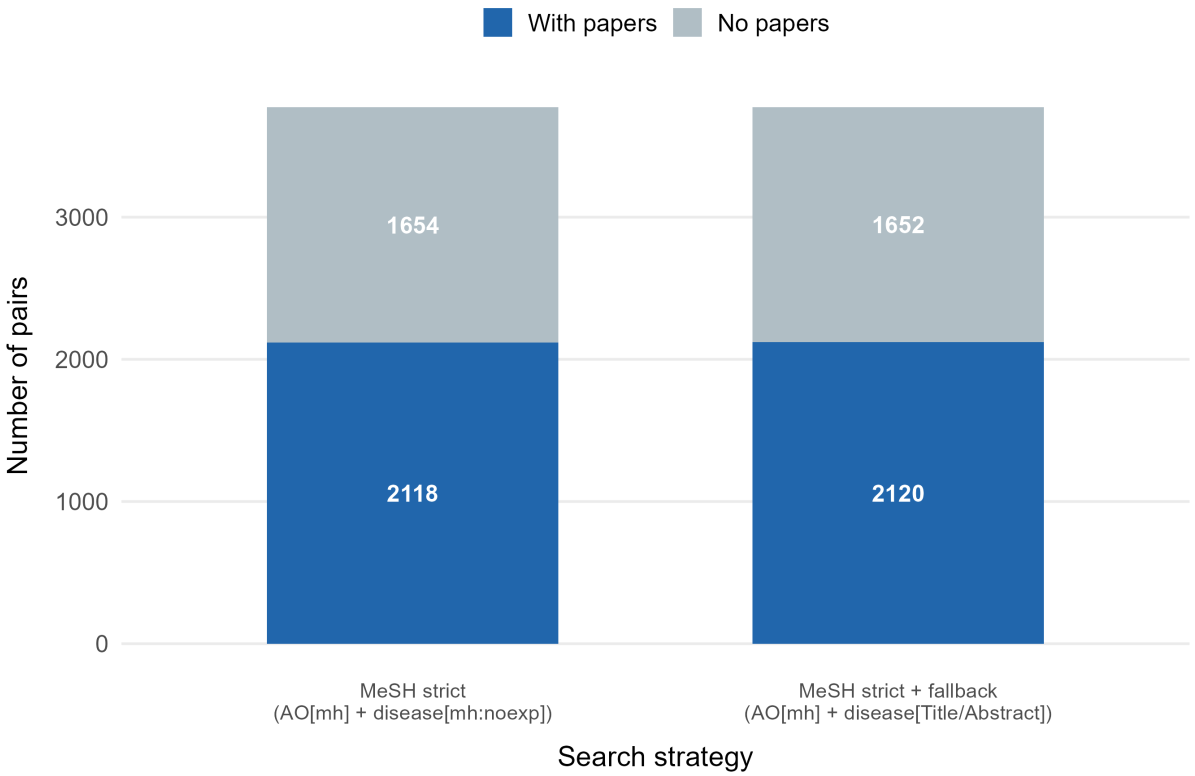


**Supplementary Fig. 5**. Comparison of PubMed retrieval strategies for Fisher-significant AO-disease pairs (FDR $< 0.05$). Given the limited increase in retrieval obtained with the fallback strategy, subsequent analyses were performed using exact MeSH-term matching.

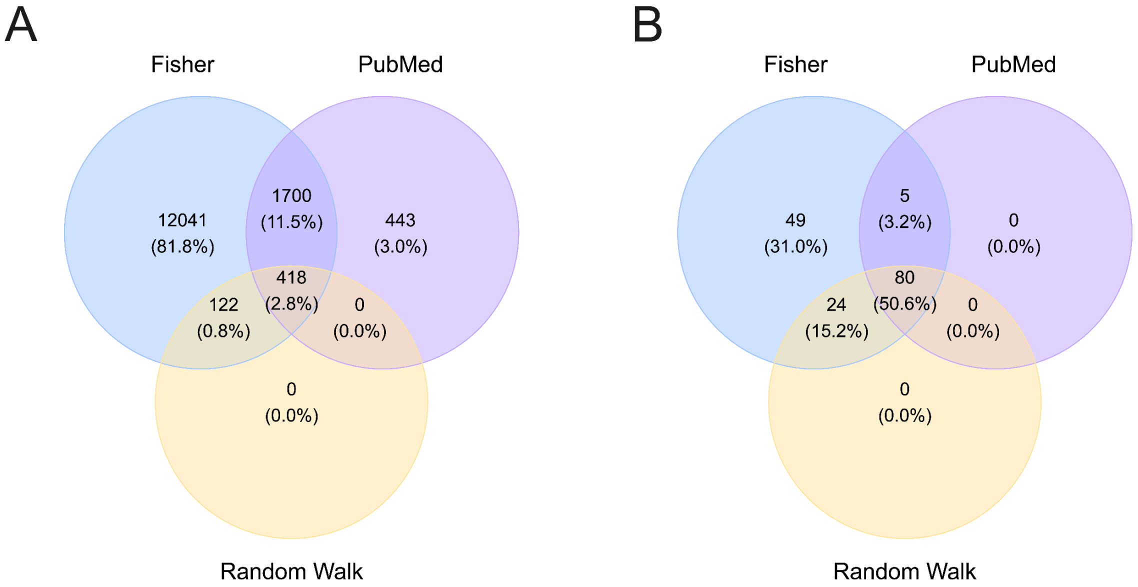


**Supplementary Fig. 6**. Overlap of AO-disease evidence across support layers. (A) Overlap of AO-disease pairs supported by Fisher-significant gene overlap, PubMed co-citation, and random-walk reconstruction. (B) Overlap of diseases represented within Fisher-supported, PubMed-supported, and random-walk-supported AO-disease pairs.

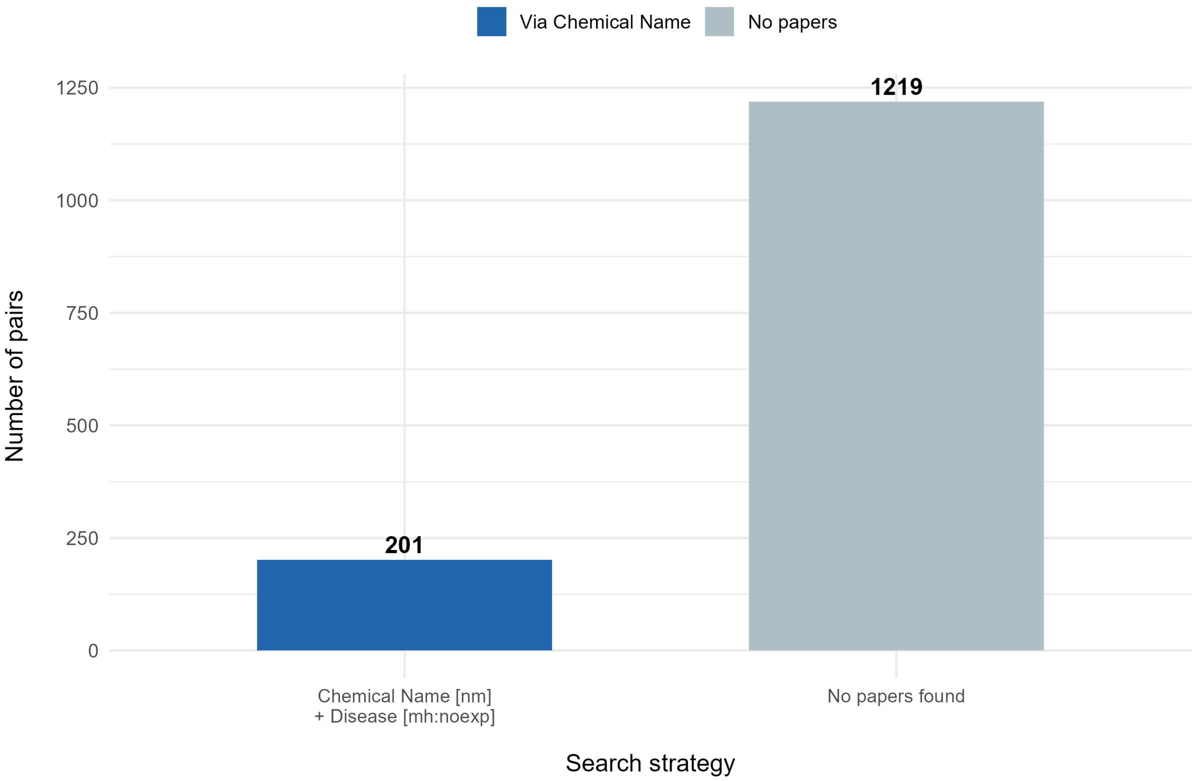


**Supplementary Fig. 7**. Comparison of PubMed retrieval strategies for 1,420 explainable phthalate-disease pairs. Bar length indicates the number of pairs, and colors denote pairs with and without retrieved publications. Subsequent analyses were based on phthalate [nm] and disease [mh:noexp] queries.

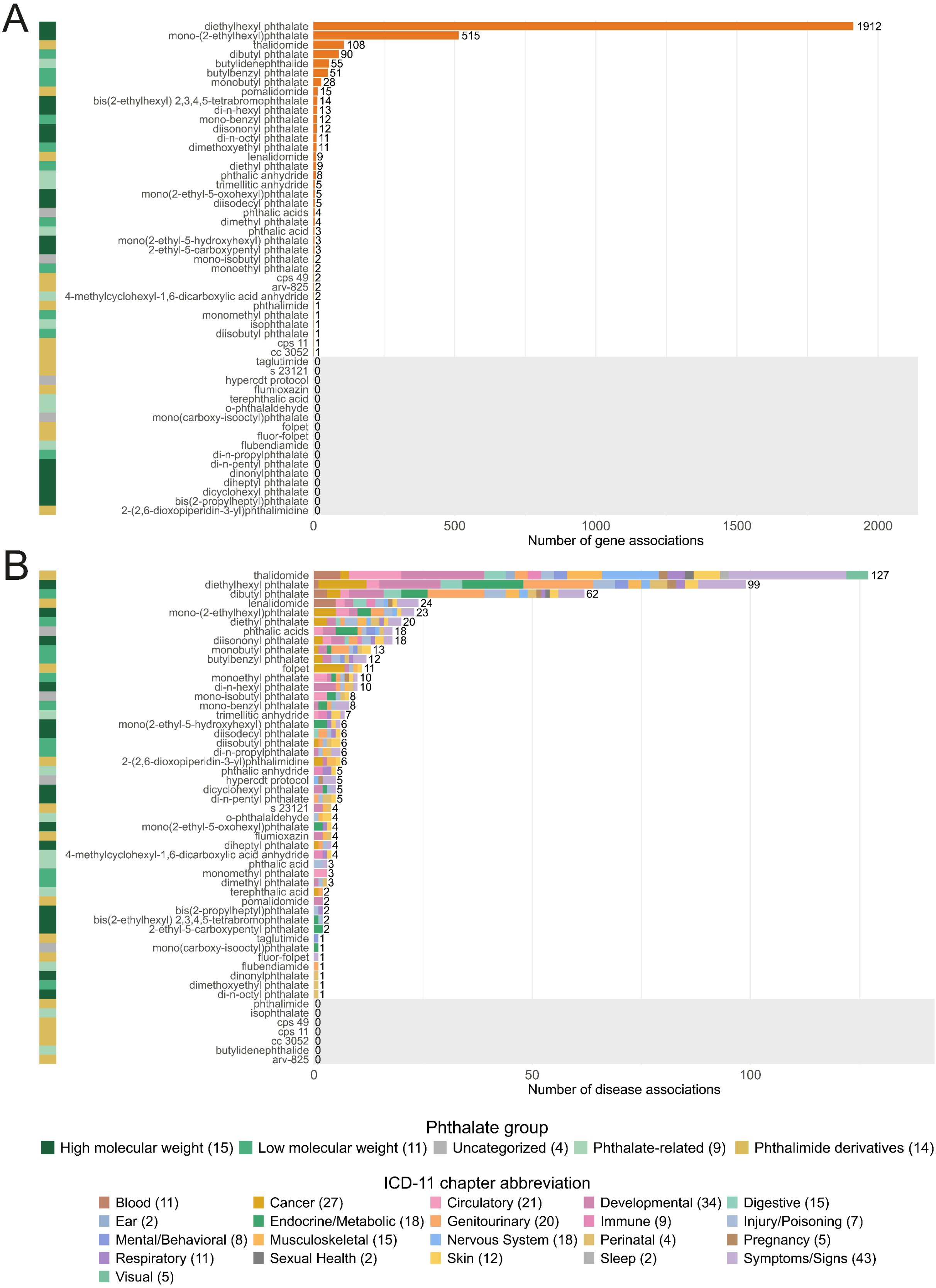


**Supplementary Fig. 8.** Distribution of phthalate-gene and phthalate-disease associations in the KG. (A) Number of gene associations per phthalate. (B) Number of disease associations per phthalate grouped by ICD-11 chapter. Grey regions indicate absence of associations.

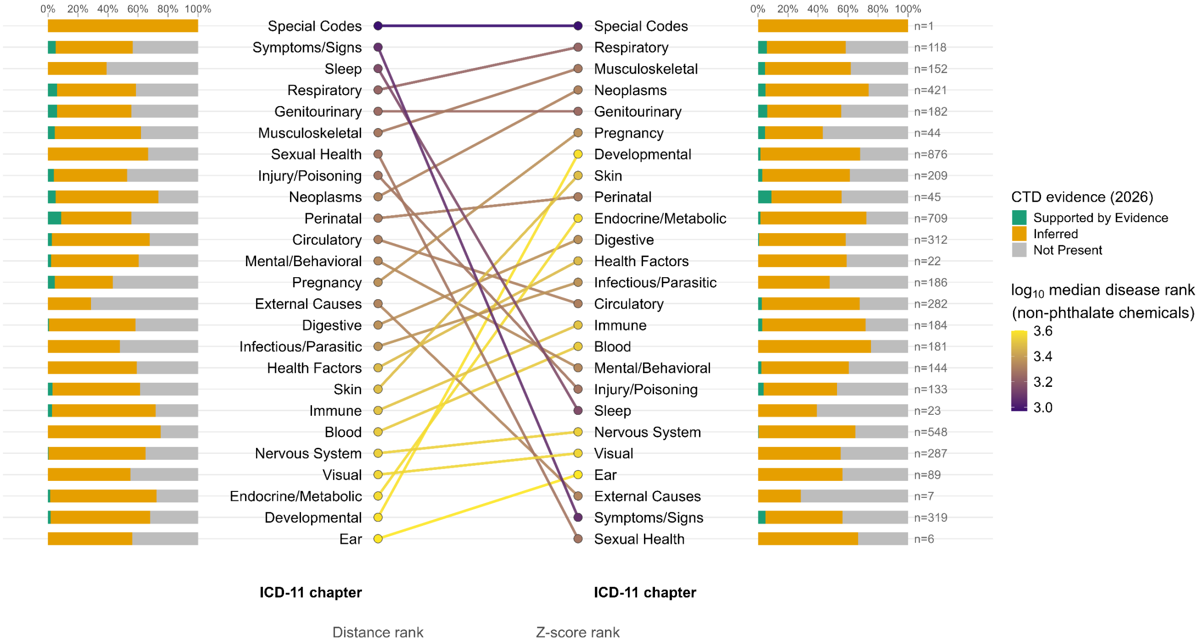


**Supplementary Fig. 9**. Changes in ICD-11 chapter prioritization following z-score-based prioritization of predicted phthalate-disease associations. Developmental anomalies, endocrine, nutritional or metabolic diseases, diseases of the skin, pregnancy-related conditions, and neoplasms were prioritized relative to the distance-based ranking, whereas symptoms, signs or clinical findings, sexual health conditions, sleep-wake disorders, injury and poisoning, and external causes were deprioritized. Stacked bars show the proportion of diseases within each chapter subsequently represented in later CTD releases as Supported by Evidence, Inferred, or Not Present.

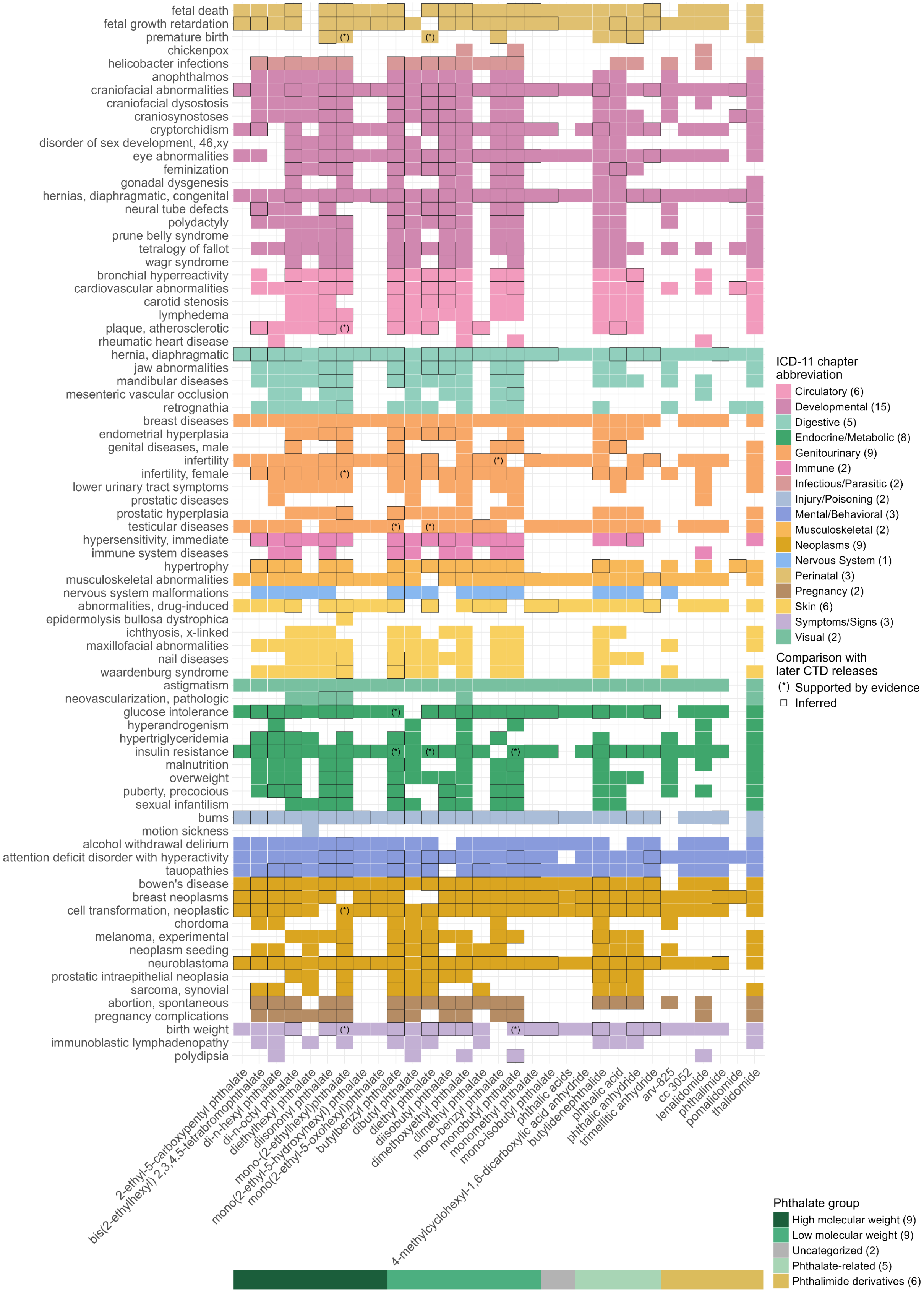


**Supplementary Fig. 10.** Classification of mechanistically explainable phthalate-disease predictions against later CTD evidence. Rows correspond to diseases grouped by ICD-11 chapter and columns to phthalates. Cell color indicates the ICD-11 chapter. Asterisks denote evidence-supported associations, and black borders denote inferred associations identified during prospective CTD validation.

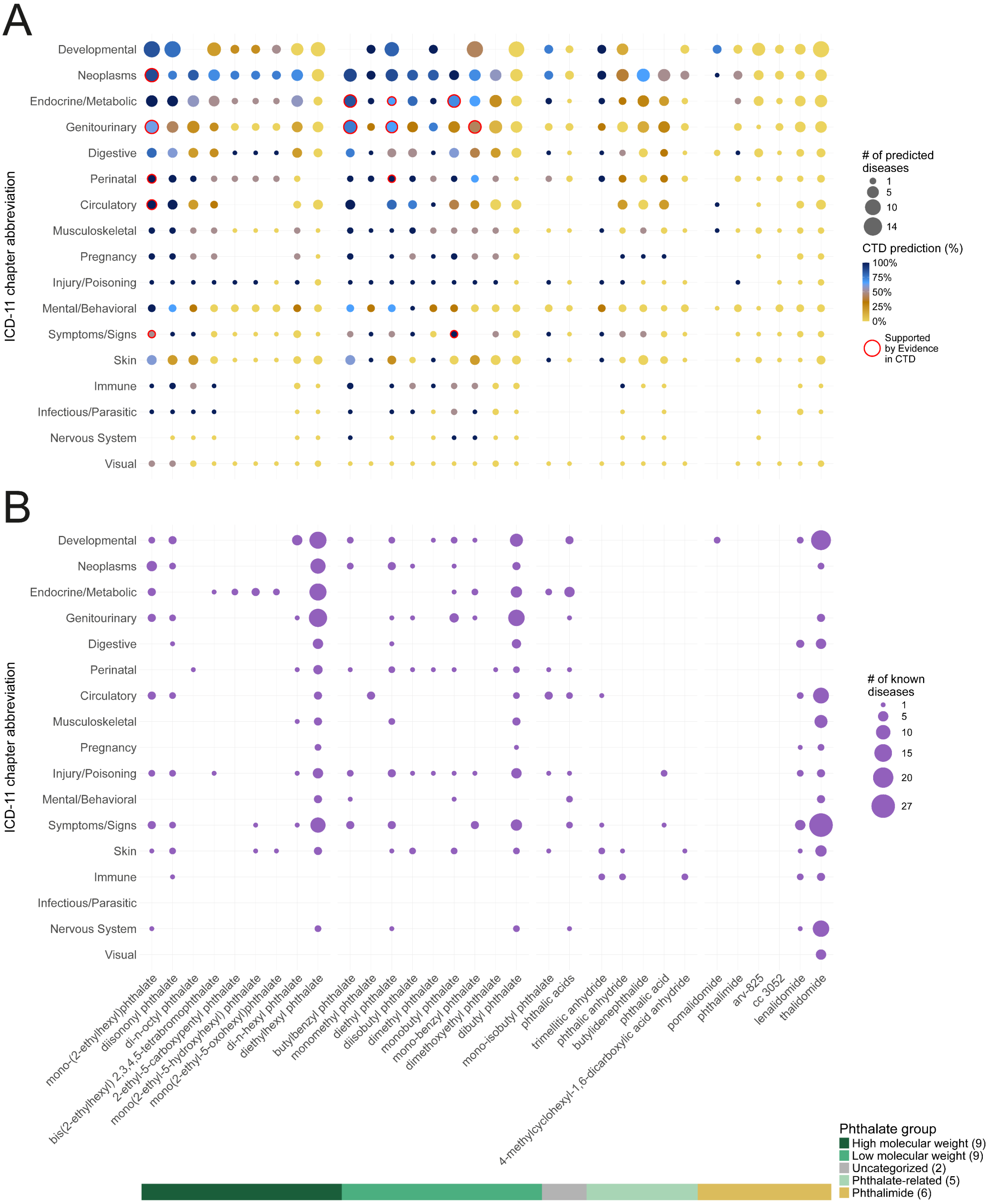


**Supplementary Fig. 11.** Classification of mechanistically explainable phthalate-disease predictions against subsequent CTD evidence. Associations were compared against CTD releases published between May 2025 and May 2026 and classified as Supported by Evidence, Inferred, or Not Present. Rows correspond to ICD-11 chapters and columns to phthalates. Bubble size indicates the number of diseases. (A) Validation of explainable predictions. Bubble color indicates the proportion of diseases subsequently reported in CTD, and outlined bubbles mark the presence of at least one curated evidence-supported association. (B) Phthalate-disease associations present in the KG before link prediction (training, validation, and test sets combined).

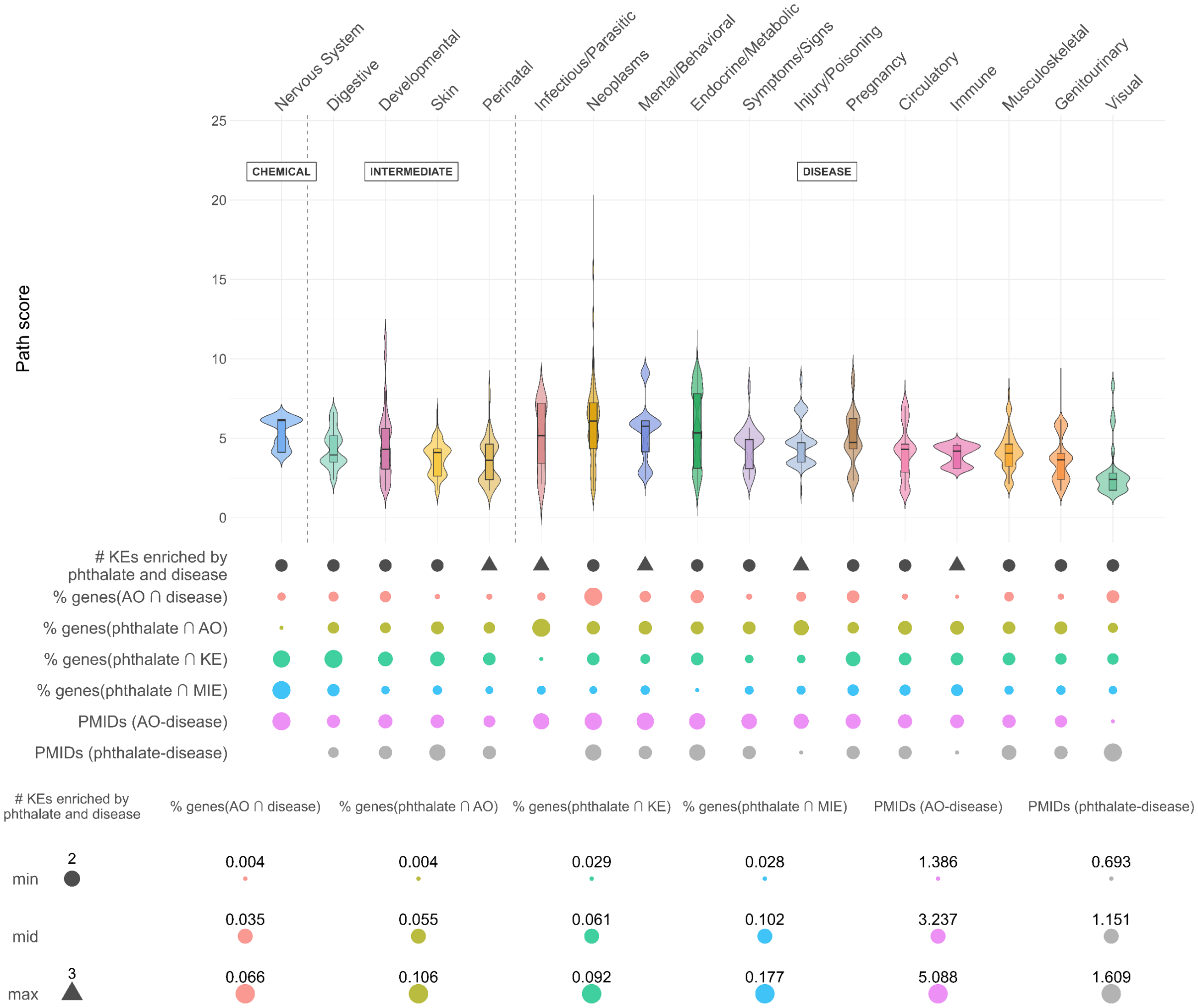


**Supplementary Fig. 12.** Decomposition of mechanistic path scores across ICD-11 chapters. Contributions of MIE-shared genes, KE-shared genes, AO-disease gene overlap, and AO-disease literature support to mechanistic path scores. Bubble size reflects normalized chapter-level median values. Literature support is shown as log1p-transformed PubMed counts (AO-disease: 3-161; phthalate-disease: 1-831 publications). Grey dots indicate mean phthalate-disease co-reporting and were not incorporated into path score calculations.

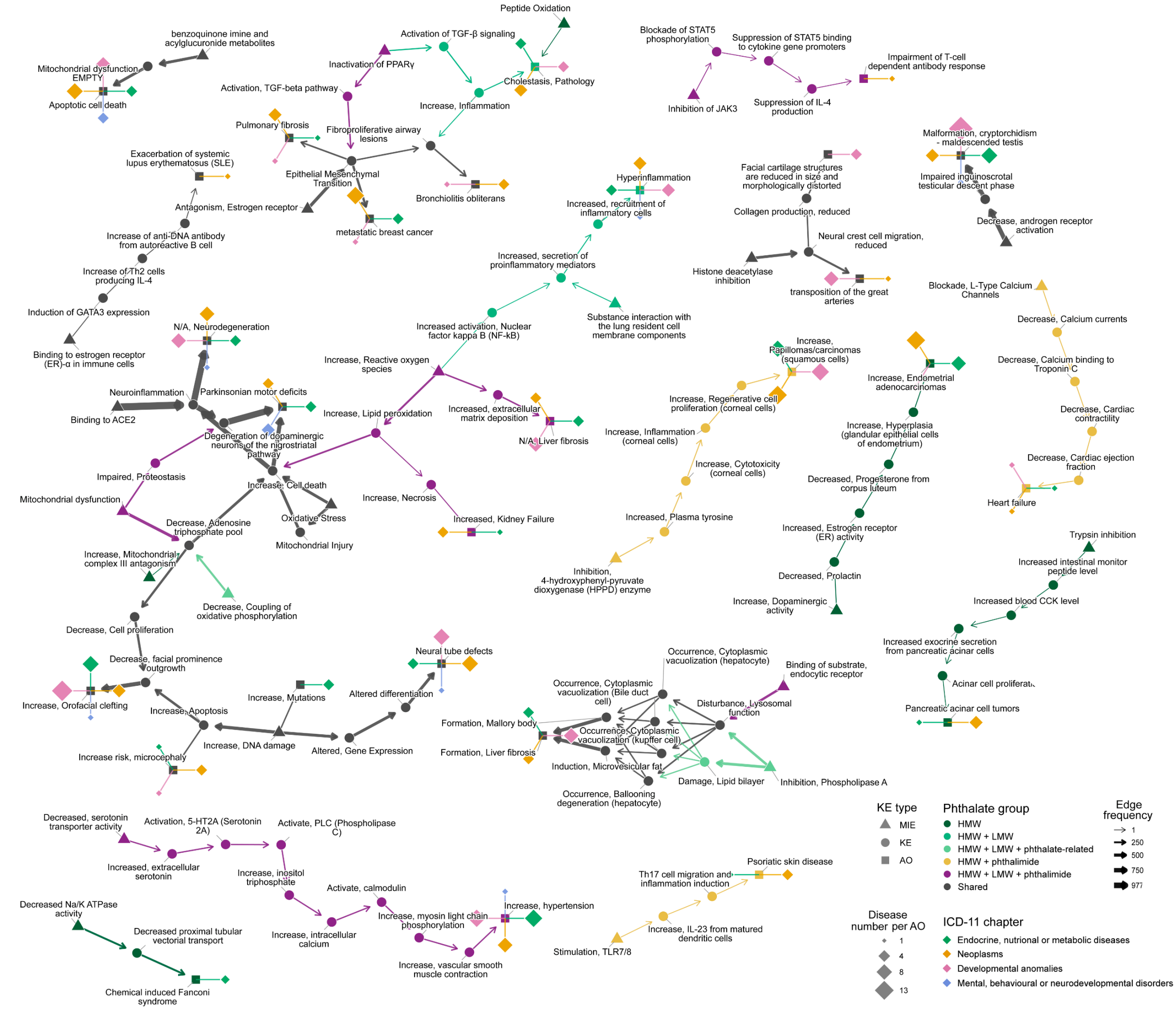


**Supplementary Fig. 13.** KE-KE subnetwork of recurrent mechanistic paths. Node color indicates KE type. AO size reflects the number of associated diseases. Edge width indicates KE-KE connection frequency across reconstructed paths. Phthalate groups and ICD-11 chapters with the highest median path scores are shown.

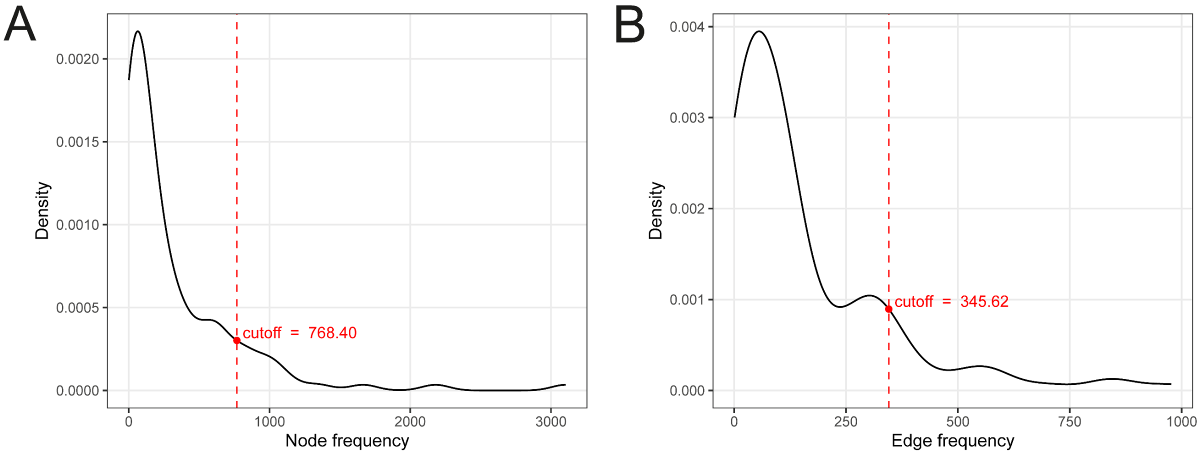


**Supplementary Fig. 14.** Frequency distribution of node and edge recurrence across KE-KE paths. (A) Distribution of KE node frequencies across reconstructed paths. (B) Distribution of directed KE-KE connection frequencies across reconstructed paths. Dashed lines indicate the high-recurrence thresholds ($cutoff = \mu + \sigma$), where $\mu$ and $\sigma$ correspond to the mean and standard deviation of the respective node and edge frequency distributions.
